# From lesion location to distributed brain organisation in picture-naming deficits

**DOI:** 10.64898/2026.12.21.775539

**Authors:** Irene Bellin, Alice Naomi Preti, Lilit Dulyan, Stephanie J. Forkel

## Abstract

Picture-naming impairment can follow damage to anatomically distinct brain regions, raising the question of how a common behavioural deficit emerges from perturbations at different locations within a distributed language system. We characterised four lesion-associated loci identified by a previous meta-analysis of picture-naming deficits across complementary levels of brain organisation. Within a data-driven brain–cognition morphospace, the four loci occupied could not be distinguished, possibly because they were too sparse for a space built from whole-brain activation maps. Term-level functional decoding, however, resolved distinct profiles, from semantic to sensorimotor, with working memory and cognitive control characterising the middle frontal locus, and naming itself was not among the top decoded terms of any locus. Despite their anatomical separation, all four intersected highly similar white matter tract profiles. Their predicted whole-brain disconnectomes were more differentiated, yet retained a restricted territory of convergence within left dorsal perisylvian white matter. Thus, the anatomical level at which language–brain relationships are interrogated changes the conclusions drawn: the same behavioural phenotype appears heterogeneous in lesion location, convergent in tract architecture, and differentiated again in distributed disconnection. A neurobiology of language therefore requires integrating local anatomy with the connectional architecture from which language behaviour emerges.

## Introduction

Naming a pictured object transforms a visual percept into a spoken word through interactions across a distributed neural system, spanning occipital regions supporting visual analysis, ventral temporal regions involved in object recognition, and temporal and frontal systems supporting lexical, phonological, and articulatory processes. This process does not follow a simple sequence of anatomically discrete centres, but depends on interactions among distributed neural territories and the connections between them (Mesulam, 1990; Catani et al., 2005; Indefrey & Levelt, 2004; Indefrey, 2011; Dick et al., 2014; Forkel & Hagoort, 2024). Consequently, impaired picture naming following focal brain injury may arise from damage at different points within this distributed architecture. Understanding how anatomically distinct lesions become associated with a common behavioural phenotype is, therefore, central to establishing the neurobiological architecture of naming deficits. The behavioural goal of picture naming is to retrieve the correct word for the depicted object. Reaching this goal depends on several processing stages working together: recognising the object, selecting the matching concept, retrieving the corresponding word, and encoding its sound form for articulation. These stages are supported by a distributed biological system, that is, a network of brain regions rather than a single area. A disruption at any of these stages, or in the connections between them, can therefore prevent the correct word from being produced and lead to a naming error (Piai & Eikelboom, 2023).

Lesion-symptom mapping provides complementary evidence on the neural substrates of behavioural impairment by identifying brain regions in which damage is systematically associated with deficits at the group level. A recent systematic review and anatomical likelihood estimation (ALE) meta-analysis by Piai and Eikelboom (2023) synthesised lesion-symptom mapping evidence for picture-naming deficits following chronic stroke (i.e. at least 1 month after the event). Across 10 studies comprising 534 individuals and 69 reported lesion–symptom associations, the analysis identified four spatially distinct clusters in the left hemisphere: an anterior temporal cluster (C1), a posterior temporal–inferior parietal cluster (C2), and clusters centred on the postcentral (C3) and middle frontal gyri (C4). Notably, no significant cluster emerged in the inferior frontal gyrus despite comparable lesion coverage of inferior frontal regions. Cluster 2 extended substantially into white matter and followed the course of the long segment of the arcuate fasciculus (Piai & Eikelboom, 2023). This white matter relationship was established descriptively based on an atlas overlay (Catani & Thiebaut de Schotten, 2008), and the broader network-level consequences associated with the four lesion-defined loci were not examined.

Anatomical location alone provides an incomplete description of the conseques of focal brain damage. Complex functions depend on interactions among distributed regions, such that the effects of a lesion can extend beyond the damaged tissue itself. Focal injury can disrupt the white matter pathways connecting distant components of a network and alter neural function in anatomically remote but connected regions, classically described as diaschisis (von Monakow, 1914; Carrera & Tononi, 2014; Catani et al., 2012). This is particularly relevant to language, where damage to white matter pathways and regions of high tract convergence has been associated with chronic naming and other language impairments (Baldo et al., 2013; Griffis et al., 2017). These mechanisms provide complementary routes through which spatially circumscribed damage can have extensive consequences for behaviour. Here, we focus specifically on structural disconnection. Normative disconnectome mapping provides a means of estimating the structural connections that are likely to be affected by damage at a given location and has previously been used to characterise distributed network vulnerability associated with language-related deficits following stroke (Thiebaut de Schotten et al., 2020; Forkel et al., 2022a). Applied to the four lesion-associated loci identified by Piai and Eikelboom (2023), this approach allows them to be compared not only according to anatomical location but also according to their predicted disconnectome (Foulon et al., 2018; Thiebaut de Schotten et al., 2020). It can therefore establish whether the arcuate involvement observed for the posterior temporal–inferior parietal cluster is specific to that locus or forms part of a broader pattern of network vulnerability shared across anatomically distinct loci associated with naming deficits.

As previously highlighted, a common deficit in naming accuracy does not necessarily reflect a common underlying impairment: failure may arise through disruption of different processes required to transform conceptual information into a spoken response. This anatomical and functional heterogeneity exemplifies a broader challenge in the neurobiology of language: behavioural functions and their biological substrates may not map onto one another in a one-to-one manner (Mesulam, 1990; Faroqi-Shah et al., 2014). Several neurobiological organisations could, therefore, account for the lesion pattern identified by Piai and Eikelboom. Three prominent hypotheses would be the following. First, the loci could intersect functionally distinct systems whose disruption compromises different processes required for successful naming. Second, spatially separated lesions could produce similar deficits because they disrupt a shared structural network. Third, there is a possibility that both principles coexist, with anatomically distinct loci differing in their functional context while converging on common connectional substrates. Distinguishing these possibilities requires moving beyond anatomical localisation to characterise how lesion-defined loci relate to both functional and structural dimensions of brain organisation. Large-scale functional meta-analysis provides one means of characterising the functional context of lesion-associated loci. Two complementary questions can be addressed using the same underlying meta-analytic functional evidence. First, functional decoding asks which cognitive activation maps show the strongest spatial correspondence with each lesion-associated locus, providing an interpretable functional profile of the territory intersected by the lesion. Second, the relationships among these cognitive maps can themselves be considered as a continuous functional architecture (Pacella et al., 2024), allowing us to ask whether different lesion-associated loci occupy similar or differentiated functional territories. The latter distinction is important because assigning individual cognitive labels to lesion-defined regions risks reducing a multidimensional functional architecture to one-region–one-function correspondences. Together, these approaches allow us to ask both which cognitive functions are most strongly associated with the territories intersected by each lesion locus and whether the four loci are functionally differentiated from one another within the broader organisation of cognition. Importantly, these analyses cannot identify the function performed by a damaged region or establish that disruption of a particular cognitive process caused the observed naming deficit. Rather, they provide complementary descriptions of the functional context of loci identified independently through lesion–behaviour associations.

Here, we ask how anatomically distinct lesion loci associated with a common picture-naming deficit are organised across complementary levels of brain organisation. Rather than assuming that a shared behavioural deficit implies a shared anatomical or functional substrate, we characterise the same four lesion-derived loci across tract-level, distributed connectional, and functional dimensions. First, we characterise the white matter pathways directly intersected by each lesion-associated locus, asking whether anatomically distinct loci converge on a shared tract architecture. Second, we estimate their whole-brain structural disconnectomes, asking whether similarity at the level of tract anatomy extends to the distributed structural consequences predicted for each locus and whether common territories of disconnection emerge across them. Third, we characterise their functional context, using term-level functional decoding and a data-driven cognitive morphospace derived from large-scale functional neuroimaging meta-analysis, asking which functions are most selectively associated with each locus, how the loci relate to one another, and how they relate to normative functional representations of naming and language. The critical comparison is therefore not simply between four lesion locations, but between levels of biological description: whether and at which level anatomically distinct perturbations associated with the same behavioural phenotype converge or remain differentiated as we move from focal anatomy through functional organisation and tract anatomy to distributed structural disconnection.

## Methods

### Data

We used the openly available data from the lesion–symptom mapping meta-analysis of picture-naming deficits by Piai and Eikelboom (2023), retrieved from the authors’ <u>Open Science Framework repository</u>. The repository contains the data and outputs associated with the original meta-analysis, including the GingerALE results used here for subsequent connectional and functional analyses. The original meta-analysis synthesised 69 foci from 10 lesion–symptom mapping studies comprising 534 individuals with left hemisphere lesions at least one month post-stroke, in which naming accuracy was analysed as a continuous score to identify brain regions where damage was associated with reduced picture-naming accuracy. Rather than approximating the reported loci using peak coordinates or spherical regions of interest, we obtained the original thresholded GingerALE cluster image and extracted each significant cluster as a binary mask in MNI space (Table S1). The original labelling was provided by GingerALE based on the Talairach Daemon atlas (Lancaster et al., 2000; Talairach & Tournoux, 1988). The white matter contribution was identified based on a diffusion tensor atlas (Catani & Thiebaut de Schotten, 2008). For this study, cluster descriptions summarise the anatomical extent of the complete ALE clusters rather than referring exclusively to the anatomical label at the ALE maximum; peak coordinates and centres of gravity are therefore reported separately (Table S1). This preserved the spatial extent and geometry of the meta-analytic results throughout all subsequent analyses.

### Tract-level connectional anatomy

To characterise the white matter pathways intersected by each lesion-associated locus, we first used Tractotron, implemented in the BCBtoolkit (Foulon et al., 2018), with the probabilistic white matter atlas of Rojkova and colleagues (2016). Tractotron provides two complementary measures for each tract: a *probability* measure, defined by the maximum tract-atlas value intersected by the lesion, and a *proportion* measure, defined as the volume of the tract intersected by the lesion divided by the total tract volume. We retained both measures to distinguish the likelihood that a lesion-associated locus intersects a tract from the spatial extent of that intersection (Table S2, S3). Tract-level profile similarity across C1–C4 was quantified using the proportion measure because it preserves variation in the extent of tract involvement, whereas the probability measure is determined by the maximum atlas value within the intersected territory.

### Whole-brain structural disconnectome mapping

Predicted structural disconnection associated with each lesion-associated locus was estimated using QuickDisco, a script distributed with the Functionnectome software (v2.5.1; Nozais et al., 2021; https://github.com/NotaCS/Functionnectome), using the normative 3T association probability priors (priors_asso_proba_3T.h5; Nozais et al., 2023; https://doi.org/10.17605/OSF.IO/FB9UC). Association priors were chosen because our hypotheses concerned the association pathways implicated in language, in particular the arcuate fasciculus, and restricting the priors to association fibres avoids disconnection estimates being dominated by projection and commissural fibres. Each of the four thresholded binary ALE cluster masks was entered independently in MNI space, generating one continuous voxelwise whole-brain disconnectome map for each lesion-associated locus (C1-4). The same normative connectivity priors and processing parameters were used for all four clusters. To quantify similarity in the spatial distribution of predicted disconnection, pairwise Pearson correlations were calculated between the four continuous, unthresholded disconnectome maps. Correlations were calculated across the union of voxels with a non-zero value in at least one of the four maps (*n* = 96,788 voxels), thereby excluding common background while retaining zero values within the analysed brain territory. Correlation coefficients were interpreted descriptively as measures of similarity between predicted disconnectome profiles rather than as inferential statistics, because neighbouring voxels are spatially dependent.

### Spatial convergence of predicted disconnection

To determine whether the four spatially distinct lesion-associated loci converged on common territories of predicted structural disconnection, we additionally quantified voxelwise overlap between the four QuickDisco maps. Because the extent of overlap in probabilistic disconnectome maps depends on the probability threshold applied, convergence was evaluated at three absolute thresholds (≥.25, ≥.50, and ≥.75). At each threshold, each disconnectome was binarised and a voxelwise conjunction map was calculated indicating the number of disconnectomes exceeding the specified probability value. We quantified the number of voxels shared by at least two, at least three, and all four lesion-associated loci at each threshold. The ≥.50 threshold was used to generate a four-way convergence mask for subsequent anatomical characterisation, comprising voxels in which all four disconnectome maps reached or exceeded a probability value of .50. The ≥.25 and ≥.75 analyses were retained as sensitivity analyses to establish whether evidence for four-way spatial convergence was dependent on the selected threshold.

### Functional decoding of the naming-related clusters

A functional decoding approach was used to estimate the cognitive functions most likely associated with each ALE cluster, using the BrainMapDecoder implemented in the NiMARE Python library (Salo et al., 2023; version 0.5.5; https://nimare.readthedocs.io/en/latest/decoding.html). This framework generates a meta-analytic functional profile for each cluster, identifying the cognitive terms associated with the region by leveraging large-scale meta-analytic neuroimaging data. Specifically, decoding was on the NeuroSynth database (Yarkoni et al., 2011; www.neurosynth.org), restricted to the curated vocabulary of cognitive terms compiled by Pacella and colleagues (2024). This collection comprised 506 meta-analytic maps; the map for the term “novel” was excluded because it contained only zeros and therefore carried no information, leaving 505 terms for the analysis. These terms were matched by exact name to the Neurosynth term features, and all 505 had a match. To prepare the data, each cluster mask and the union of the four clusters, was resampled to match the resolution (2 mm) and affine orientation of the NeuroSynth dataset using *nilearn.image.resample_to_img*. For each cluster mask we identified the studies reporting at least one activation peak inside it (for cluster 1-4, respectively 1,063, 996, 881 and 620 studies; 2,988 for the union), and ran the functional decoding on this subset. Terms were ranked according to their reverse-inference z-scores (*zReverse*), reflecting the most selective functional associations. Statistical significance was assessed with Benjamini-Hochberg false discovery rate correction across the 505 terms (q < 0.05; Benjamini-Hochberg, 1995), and for each cluster the 20 highest-ranked terms surviving correction were retained (all 20 for C1-C3 and 11 for C4). Terms were used as defined in Neurosynth: morphological variants (e.g. *memory* and *memories*) are separate features and were kept as distinct terms. As a sensitivity analysis, the selection was repeated after merging all morphological variants of the same word (singular/plural and -ed/-ing forms) and the abbreviations of *theory of mind* and *working memory* (Fig. S2; merged groups listed in Table S5). For display only, terms were classified as *language/semantic* if they referred to linguistic units, structure, or meaning (including *phonological* and *semantic memory*), and as *speech/auditory* if they referred to sound, its perception (including *music*), or speech.

### Brain-Cognition morphospace

To examine functional organisation beyond individual cognitive labels, we additionally situated the lesion-associated loci within the cognitive morphospace developed by Pacella et al. (2024). The morphospace was constructed from 506 Neurosynth meta-analytic activation maps from the 2017 Neurosynth dataset, thresholded at z ≥ 3.4, by representing each map across 440 cortical and subcortical parcels derived from the multimodal cortical parcellation (MMP; Glasser et al., 2016) and the Automated Anatomical Labelling Atlas 3 (AAL3; Rolls et al., 2020), and embedding their distributed functional profiles into a three-dimensional space using uniform manifold approximation and projection (UMAP; McInnes et al., 2018). Mean z values were extracted within each parcel. The published model used Euclidean distance, 15 nearest neighbours, and a minimum distance of 0.1. We reconstructed the 440-feature representation used to fit the published model. Because the feature order is not documented in the archived materials accompanying Pacella and colleagues (2024; https://github.com/vale-pak/BCS), we recovered it from the training data stored in the published model, matching each feature to the parcel whose values across all 506 reference maps it reproduced. Rebuilding all 506 reference maps reproduced the original features to within 9.1 × 10⁻⁷ for 438 of the 440 parcels (the two hippocampal parcels differed slightly and contained no ALE signal in any cluster). Reference maps passed through the model in this order returned close to their own positions (median error across 100 projections: *naming* 0.27, *language* 0.18, *pain* 0.20, *auditory* 0.16; median across 60 randomly selected maps: 0.26), whereas alphabetical feature order displaced them substantially (median 2.23). For each of the four significant lesion-associated ALE clusters (C1–C4), the original ALE Z values were retained within the significant cluster mask and values below z = 3.4 were set to zero, matching the threshold applied to the reference maps and required for new maps. Mean values were then extracted within each of the same 440 parcels, in the same feature order. This yielded one 440-dimensional lesion-derived parcel profile for each of C1–C4.

The published UMAP model was retained without refitting, thereby preserving the geometry of the original brain–cognition morphospace, and was run in its original software environment (Python 3.8, umap-learn 0.5.1, numba 0.53.1). Each of the four 440-dimensional lesion-derived profiles was transformed using the previously fitted model and thereby projected as a new observation into the existing three-dimensional morphospace; the lesion-derived data therefore did not contribute to the embedding. Because UMAP projection of new data is stochastic, each profile was projected 100 times. Each cluster’s position was taken as the median across runs, and all subsequent measures were computed for every run and summarised as the median across runs. To assess where uninformative input projects, an empty (all-zero) profile was projected in the same way. Following projection, Euclidean distances were calculated between each lesion-derived projection and the 506 reference maps, using the unrounded reference coordinates stored in the published model. Reference maps were linked to their Neurosynth terms using the ordered 506-map reference table accompanying the morphospace. Functional neighbourhoods were defined as the 10, 20, and 30 nearest reference maps, and their similarity between clusters was quantified pairwise with the Jaccard index (the size of the intersection divided by the size of the union of the two sets of nearest maps). To test whether any cluster was separated from the others, we counted the proportion of runs in which C1 overlapped less with every other cluster than C2–C4 overlapped among themselves (k = 20). Pairwise Euclidean distances between the projected positions of C1–C4 were also calculated. Given that all four loci were derived from picture-naming impairment, the Neurosynth *naming* map was ranked among all 506 reference maps by its distance from each projection; the same ranking was computed for related reference maps (*names, picture, object, word, language, lexical, phonological, semantic, and speech production*) to assess whether any separation was specific to the *naming* term. For visualisation, Fig. 6 shows latent dimensions 2 and 3 of the embedding, and the 15 reference maps nearest to each cluster’s median position are highlighted.

## Results

### Lesion-associated loci show distinct anatomical distributions but widespread predicted disconnection

We first characterised the four lesion-associated loci for picture-naming deficits identified by the ALE meta-analysis of Piai and Eikelboom (2023) (Fig. 1a). The original thresholded ALE cluster binarised masks were used throughout the analyses, preserving their spatial extent rather than approximating the loci from their peak coordinates. The four clusters occupied spatially distinct territories within the left hemisphere: an anterior temporal cluster (C1; centre of gravity: *x* = −46.31, *y* = −3.89, *z* = −18.48), a posterior temporal–inferior parietal cluster (C2; *x* = −42.19, *y* = −43.61, *z* = 20.30), a postcentral/perisylvian cluster (C3; *x* = −60.81, *y* = −11.64, *z* = 11.77), and a middle frontal cluster (C4; *x* = −34.49, *y* = 38.58, *z* = 20.67; Table S1). Despite their anatomical separation, normative disconnectome mapping indicates extensive structural consequences for each of the four lesion-associated loci (Fig. 1b,c).

**Figure 1.**
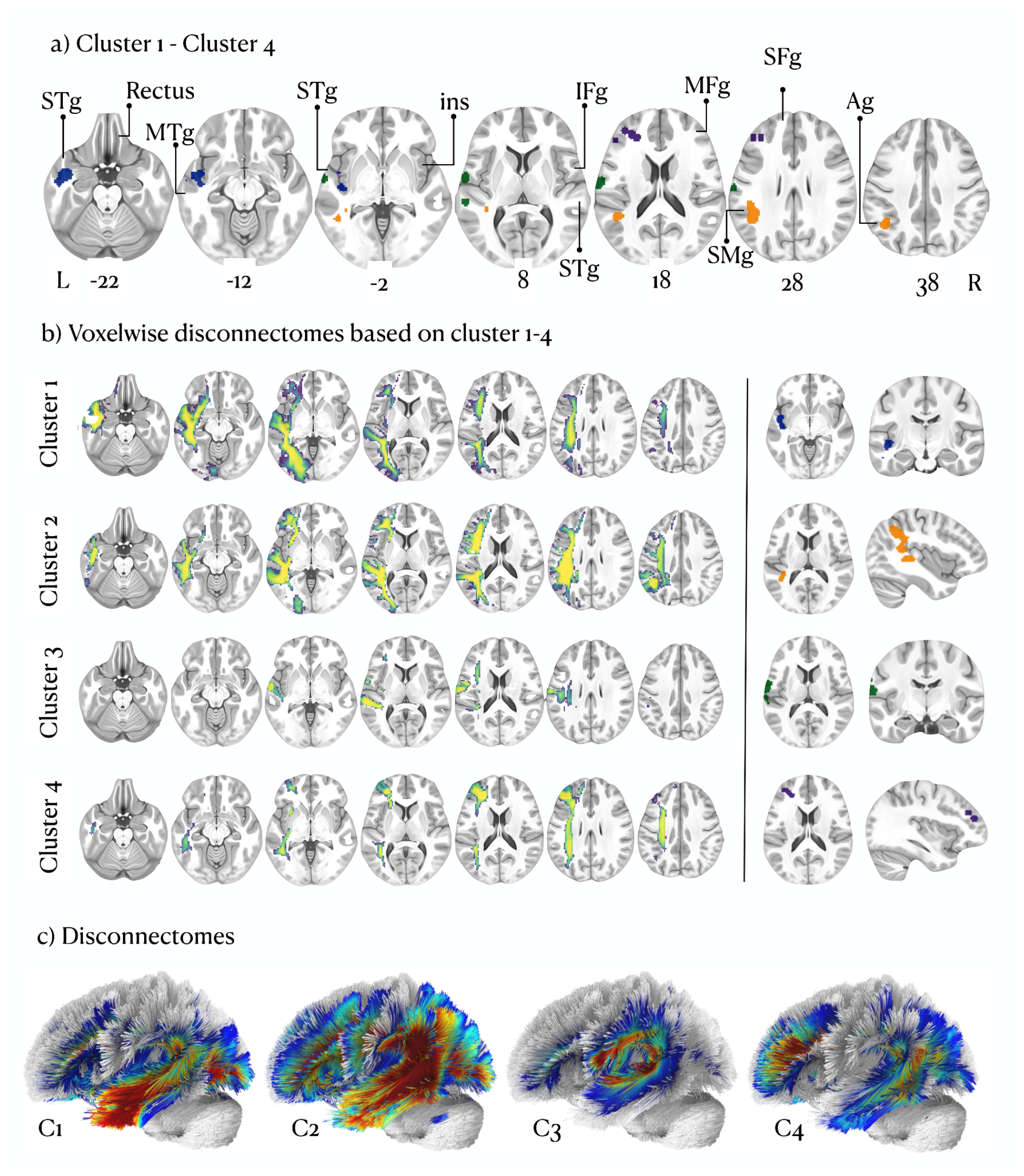
Lesion-associated loci and their predicted structural disconnection profiles. **a**, Spatial distribution of the four significant clusters identified in the ALE meta-analysis of picture-naming deficits, displayed on axial sections in MNI space. Colours distinguish the anterior temporal (C1, blue), posterior temporal–inferior parietal (C2, orange), postcentral–perisylvian (C3, green), and middle frontal (C4, purple) clusters. Slice coordinates indicate MNI *z* coordinates in millimetres. **b**, Predicted whole-brain structural disconnection associated with each lesion-defined locus, estimated using QuickDisco and the 3T association probability priors of the Functionnectome. Rows correspond to C1–C4 and show the spatial distribution of the resulting voxelwise disconnectome maps, with the corresponding lesion-associated locus shown in its cluster colour thresholded 0.5-1. **c**, Three-dimensional tractography visualisations illustrating the distributed white matter architecture associated with each lesion-defined locus (C1–C4). Tractography renderings are shown for anatomical visualisation and do not constitute additional quantitative analyses. All lesion masks and disconnectome analyses were performed in MNI space.

### Connectional convergence across lesion-associated loci

Despite their distinct anatomical locations, the four lesion-associated loci showed substantial similarity in their tract-level connectional profiles across both the main language-related pathways (Fig. 2a) and the broader white matter atlas (Fig. 2b, Fig. 2c; Tables S2-S3). To quantify atlas-wide similarity without inflating correspondence through shared near-zero values in contralateral pathways, pairwise correlations were calculated across 36 left-sided and unpaired atlas tracts (Fig. 2b). Similarity was greatest between the anterior temporal and posterior temporal–inferior parietal loci (C1–C2: *r* = .99), followed by C1–C3 (*r* = .92) and C2–C3 (*r* = .91). C4 showed lower correspondence with C1 and C2 (both *r* = .87), while the postcentral/perisylvian and middle frontal loci showed the greatest differentiation (C3–C4: *r* = .69). Thus, the four loci shared a substantial connectional architecture, but this convergence was not uniform: it was strongest between the temporal loci and accompanied by increasing differentiation of the postcentral/perisylvian and frontal loci. High involvement was not restricted to the dorsal arcuate system. There were also substantial contributions observed across other association pathways, commonly associated with a ventral system, namely the inferior fronto-occipital fasciculus (IFOF). Against this shared connectional background, individual pathways showed quantitative differentiation between loci. For example, involvement of the anterior arcuate segment was lower for C4 (68.77%) than for C1–C3 (92.30–99.06%), while the frontal aslant, inferior longitudinal, and uncinate fasciculi also varied in their relative involvement across loci (Tables S2-S3). The latter are part of the motor and ventral system (Saur et al., 2008; Dick et al., 2019). Together, these results indicate that the four lesion-associated loci are not characterised by discrete tract-specific profiles. Rather, anatomically distinct regions associated with picture-naming impairment intersect a substantially shared connectional architecture.

**Figure 2.**
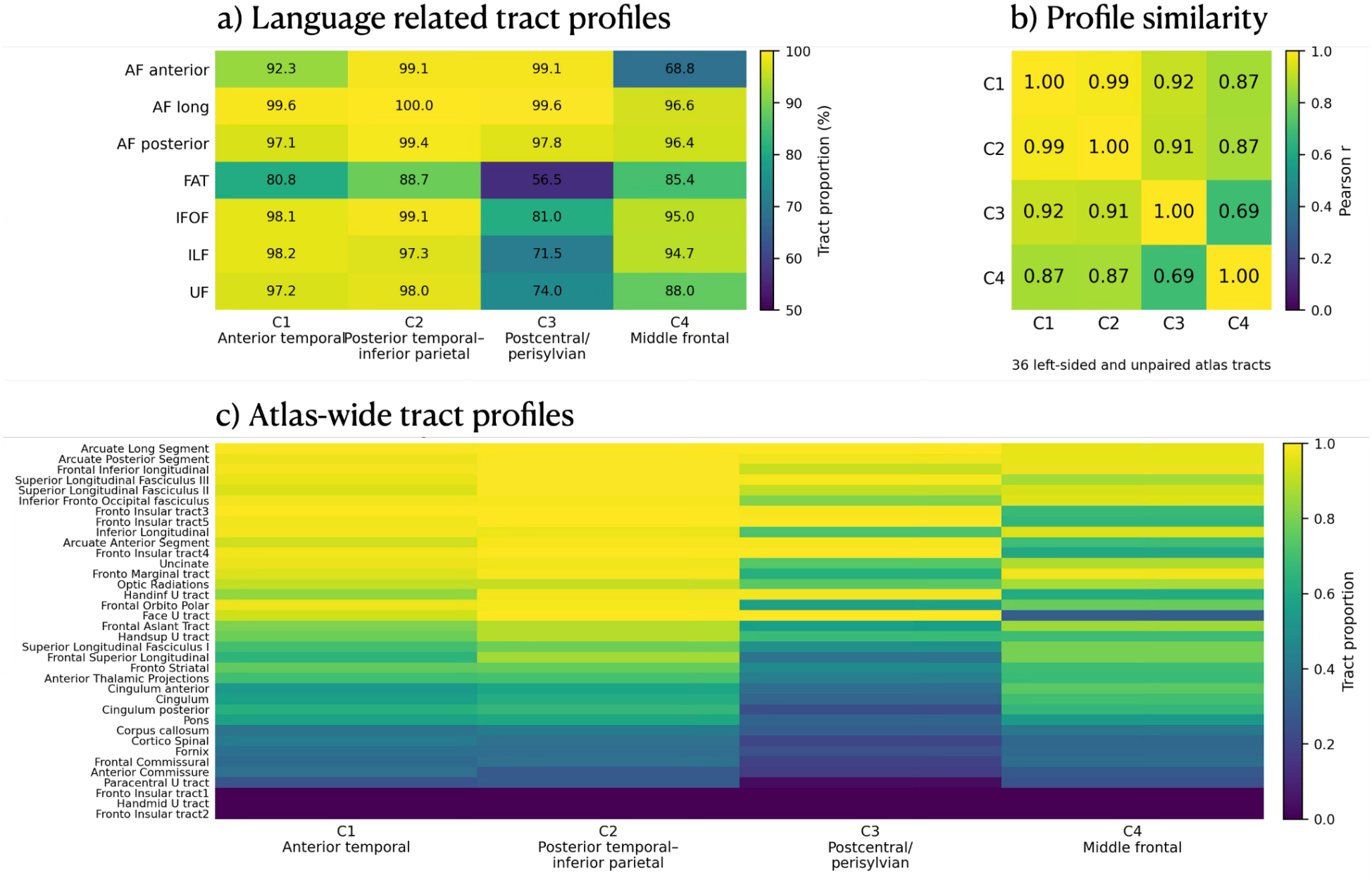
Tract-level connectional profiles of lesion-associated picture-naming loci. **a**, Tract-level profiles for seven a priori language-related white matter pathways across the four lesion-associated loci. Values indicate the Tractotron proportion measure (%) for the anterior, long, and posterior segments of the arcuate fasciculus (AF), frontal aslant tract (FAT), inferior fronto-occipital fasciculus (IFOF), inferior longitudinal fasciculus (ILF), and uncinate fasciculus (UF). **b**, Pairwise similarity between atlas-wide tract profiles, quantified using Pearson correlations across 36 left-sided and unpaired atlas tracts. Right-hemisphere tracts were excluded to prevent shared near-zero values from inflating profile similarity. Correlations are used as descriptive measures of connectional similarity rather than for statistical inference. **c**, Atlas-wide tract profiles underlying the similarity analysis in **b**, ordered according to mean tract proportion across the four loci. C1, anterior temporal; C2, posterior temporal–inferior parietal; C3, postcentral/perisylvian; C4, middle frontal. Tract-level measures were derived using Tractotron and probabilistic white matter atlases in MNI152 space.

### Disconnectome

The four lesion-associated loci generated partially overlapping but differentiated whole-brain disconnectome profiles. Pairwise spatial correlations between the continuous Disconnectome maps ranged from *r* = .26 to .65 (Fig. 3). Similarity was greatest between the anterior temporal and posterior temporal–inferior parietal loci (C1–C2, *r* = .65) and between the posterior temporal–inferior parietal and middle frontal loci (C2–C4, *r* = .64). By contrast, the postcentral–perisylvian and middle frontal loci showed the least similar profiles (C3–C4, *r* = .26). The remaining comparisons showed intermediate similarity (C1–C3, *r* = .37; C1–C4, *r* = .47; C2–C3, *r* = .51). Thus, spatially distinct loci associated with the same picture-naming deficit were characterised by neither identical nor wholly independent predicted connectional profiles.

**Figure 3.**
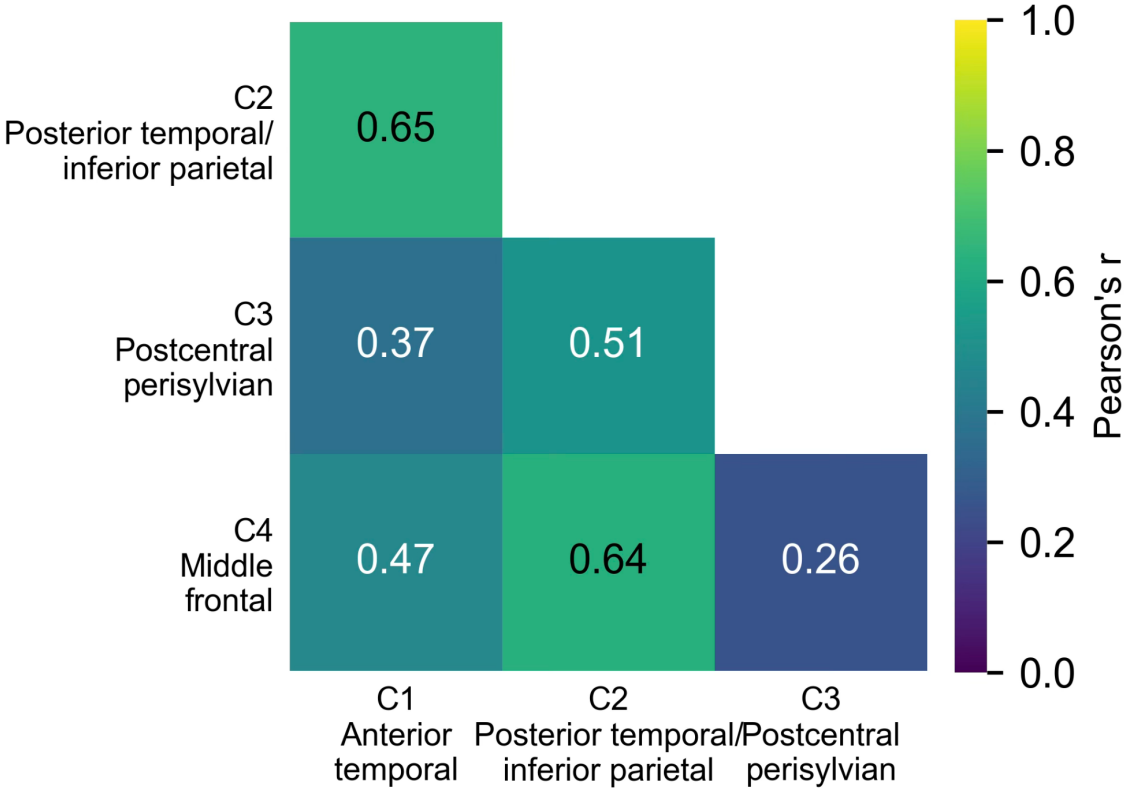
Similarity of whole-brain disconnectome profiles across lesion-associated picture-naming loci. Pairwise spatial similarity between the continuous, unthresholded Disconnectome maps generated for the four lesion-associated loci was quantified using Pearson’s correlation coefficient (*r*). Correlations were calculated across the union of voxels with non-zero values in at least one of the four disconnectome maps (*n* = 96,788 voxels), thereby excluding common background voxels while retaining the complete continuous disconnection profiles. Higher coefficients indicate greater similarity in the spatial distribution and relative magnitude of predicted structural disconnection. C1, anterior temporal; C2, posterior temporal–inferior parietal; C3, postcentral–perisylvian; C4, middle frontal.

Nevertheless, a spatially restricted territory of predicted disconnection was shared across all four loci. At a probability threshold of ≥.50, 645 voxels were common to all four disconnectomes, with 3,723 voxels shared by at least three and 9,648 by at least two loci (Fig. 4; Table S4). Four-way convergence remained evident at a more stringent threshold of ≥.75 (133 voxels), indicating that the shared territory was not attributable solely to low-probability extensions of the disconnectome maps.

**Figure 4.**
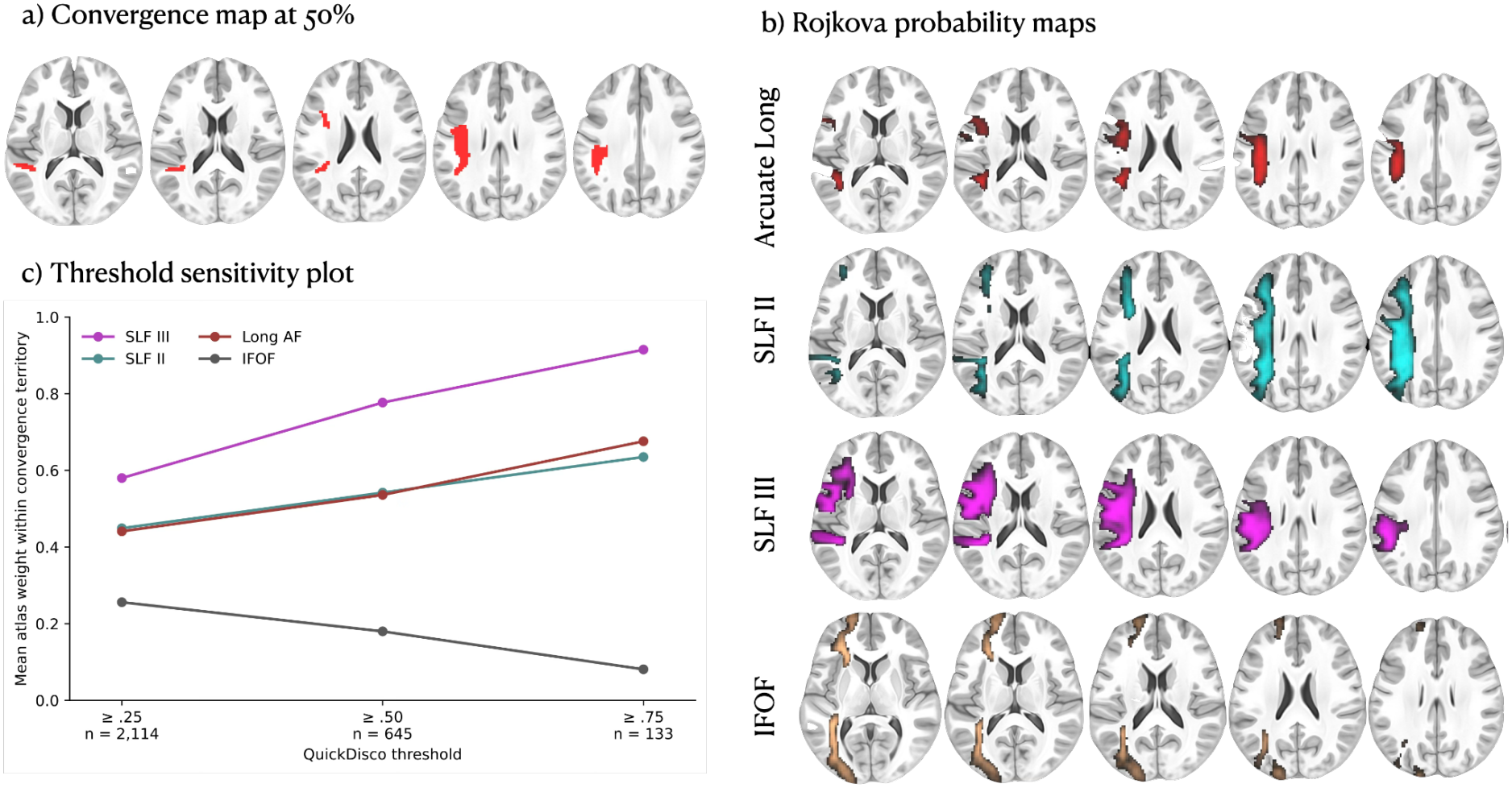
Anatomical convergence of predicted structural disconnection. The four-way convergence map **(a**) shows voxels reaching the specified disconnectome map-value threshold across all four lesion-associated loci (0.5). **b)** Probabilistic maps of the left long arcuate, SLF II, SLF III, and IFOF illustrate the corresponding white matter anatomy based on the Rojkova atlas (Rojkova et al., 2016). **c)** The line plot shows mean tract atlas weight within the four-way convergence territory at increasingly stringent disconnection thresholds. As the shared territory contracted from 2,114 voxels at ≥.25 to 645 at ≥.50 and 133 at ≥.75, correspondence with the long arcuate, SLF II, and SLF III increased, whereas correspondence with the IFOF decreased.

The shared disconnectome territory showed a stable anatomical organisation across thresholds. Although the four-way convergence territory decreased from 2,114 voxels at a map-value threshold of ≥.25 to 645 voxels at ≥.50 and 133 voxels at ≥.75, its anatomical correspondence became increasingly concentrated within left dorsal association white matter (Fig. 4). At ≥.25, the convergence territory showed substantial correspondence with the left SLF III (mean atlas weight = .58; 80.4% of convergence voxels), SLF II (.45; 83.6%), and long segment of the arcuate fasciculus (.44; 80.7%). At ≥.50, coverage increased to 93.8%, 92.7%, and 93.0%, respectively. At the most stringent threshold (≥.75), the long arcuate supported 100% of convergence voxels, while SLF II and SLF III each supported 99.2%; mean atlas weights increased to .68, .63, and .92, respectively. By contrast, correspondence with the left IFOF decreased with increasing threshold (.26, .18, and .08, respectively). Thus, increasingly stringent four-way convergence preferentially isolated a spatially restricted territory at the intersection of overlapping left dorsal perisylvian association pathways.

### Functional decoding

Functional decoding of the four ALE meta-analysis clusters against the 505-term vocabulary produced distinct but partly overlapping functional profiles (Fig. 5). The top-20 lists of terms surviving FDR correction comprised 52 terms. Three terms (auditory, language, and speech) ranked among the top 20 terms of C1, C2, and C3; 13 further terms were shared by two clusters, and no term was shared by all four. Merging morphological variants did not change this pattern (51 terms; four terms shared by C1–C3, none by all four; Fig. S2).

**Figure 5.**
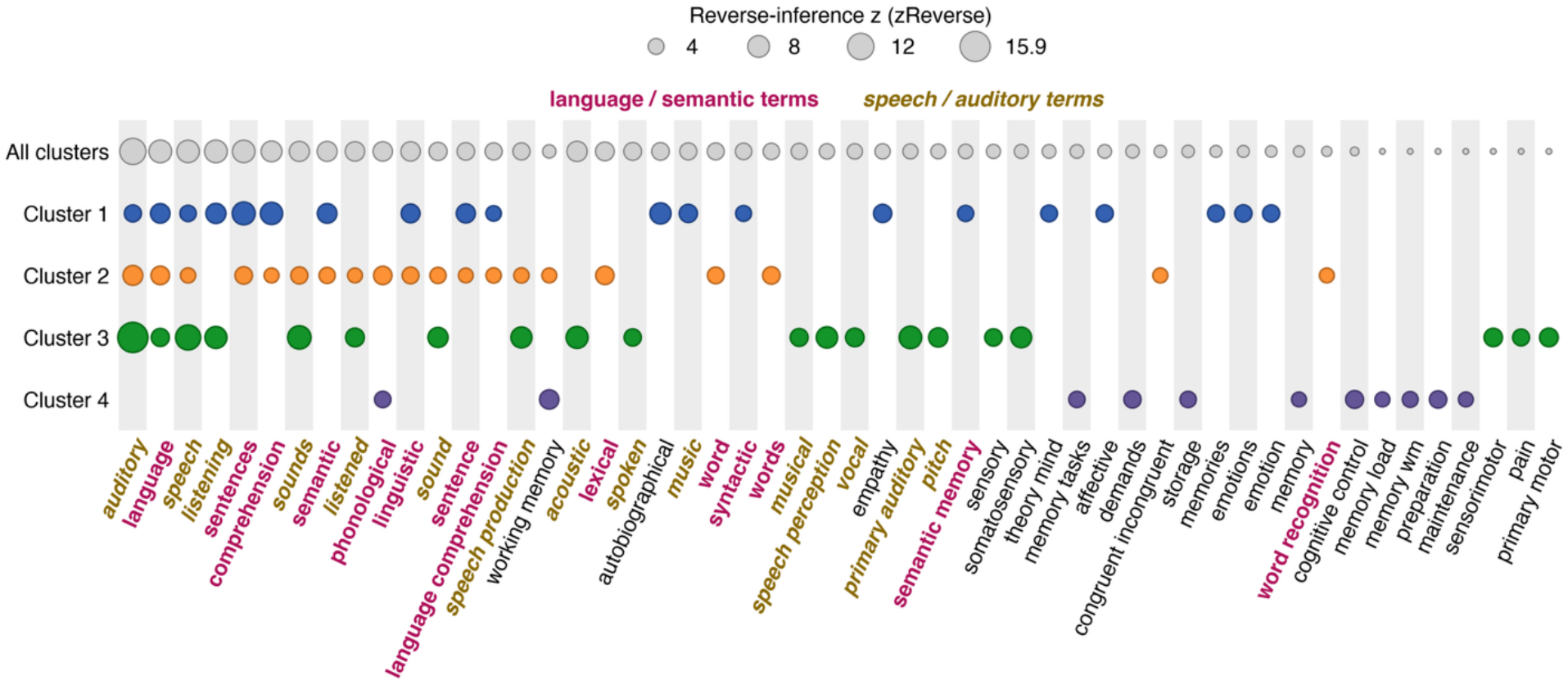
Functional decoding of the four ALE clusters associated with picture-naming deficits. Each column is a cognitive term from the 505-term vocabulary of Pacella and colleagues (2024), decoded against the Neurosynth database (v7) with the BrainMap decoder implemented in NiMARE (Salo et al., 2023). Rows show the four significant clusters of the lesion–symptom meta-analysis of picture naming (Piai & Eikelboom, 2023) and, in grey, their union. Bubble area is proportional to the reverse-inference z-score (zReverse) of the term for the cluster. For each cluster, the 20 terms with the highest zReverse that survived Benjamini–Hochberg correction (q < 0.05) are shown (all 20 for C1–C3; 11 for C4). Terms are shown as defined in Neurosynth, so morphological variants (e.g. sentence and sentences) appear as separate terms; Fig. S2 shows the same analysis with variants merged. Terms referring to linguistic units, structure, or meaning (language/semantic; including phonological and semantic memory) are shown in pink bold, and terms referring to sound, its perception, or speech (speech/auditory; including music) in gold bold italic; all other terms are in black.

In C1, the highest reverse-inference z-score was for sentences (zReverse = 9.0), followed by comprehension (8.4) and autobiographical (7.5). The profile combined language and semantic terms (sentences, sentence, comprehension, semantic, language, linguistic, syntactic, language comprehension) with terms that did not appear in the top 20 of any other cluster, related to autobiographical and semantic memory (autobiographical, memories, semantic memory), to affect and social cognition (empathy, emotion, emotions, affective, theory mind), and to music (5.4).

C2 was characterised by *auditory* (6.5), *language* (5.6), *phonological* (5.5) and *lexical* (5.5) terms. It shared language terms with C1 (*linguistic, semantic, sentence, sentences, comprehension, language comprehension*) and auditory-speech terms with C3 (*sound, sounds, speech production, listened*), in addition to *auditory*, *language* and *speech*, which it shared with both. It also shared *phonological* and *working memory* with C4. Terms found only for C2 were related to word-level processing (*lexical, word, words, word recognition*), together with one task-related term (*congruent incongruent*).

C3 showed the strongest associations, with reverse-inference z-scores markedly higher than for the other clusters. The most relevant terms were *auditory* (zReverse = 15.9), followed by *speech* (10.9), *primary auditory* (8.6), *acoustic* (8.2), *listening* (8.2), *speech perception* (7.7), and *speech production* (7.5). Its further speech/auditory related terms were *sound*, *pitch*, *listened*, *vocal*, *musical*, and *spoken*. It was the only cluster with sensorimotor-related terms in its top 20 (*somatosensory*, *primary motor*, *sensorimotor*, *sensory*, and *pain*).

C4 differed from the other three. Apart from *phonological* (4.3; shared with C2), its top terms did not include language-related terms. Instead, the profile was dominated by memory and cognitive control terms: *working memory* (6.2), *cognitive control* (5.2), *preparation* (4.9), *demands* (4.8), *storage* (4.2), *memory tasks* (4.2), *memory wm* (4.0), *maintenance* (3.4), *memory load* (3.4), and *memory* (3.4). Only these 11 of its top 20 terms survived FDR correction.

### Brain-cognition morphospace

Projection of the lesion-defined clusters into the brain–cognition morphospace (Pacella et al., 2024) did not distinguish the four loci (Fig. 6a). Their projected positions were separated by median Euclidean distances of 0.30–0.38, within the run-to-run variability of each projection (95th percentile of displacement: 0.64–0.73), and their nearest reference maps overlapped to a similar degree for every pair of clusters (median Jaccard: k = 10, 0.33–0.43; k = 20, 0.48–0.60; k = 30, 0.56–0.64), with wide ranges across runs. No cluster was consistently separated from the others: the anterior temporal cluster (C1) overlapped less with every other cluster than C2–C4 overlapped among themselves in only 11% of runs (k = 20). All four clusters projected close to the position of an empty (all-zero) map (Fig. 6a, inset; 0.05–0.09 units from their median positions), consistent with the few parcels each covered at the published threshold (2–7 of 440, compared with a median of 118 for the reference maps). The morphospace may therefore not have been able to resolve these focal loci, rather than indicating that they share a functional neighbourhood.

**Figure 6.**
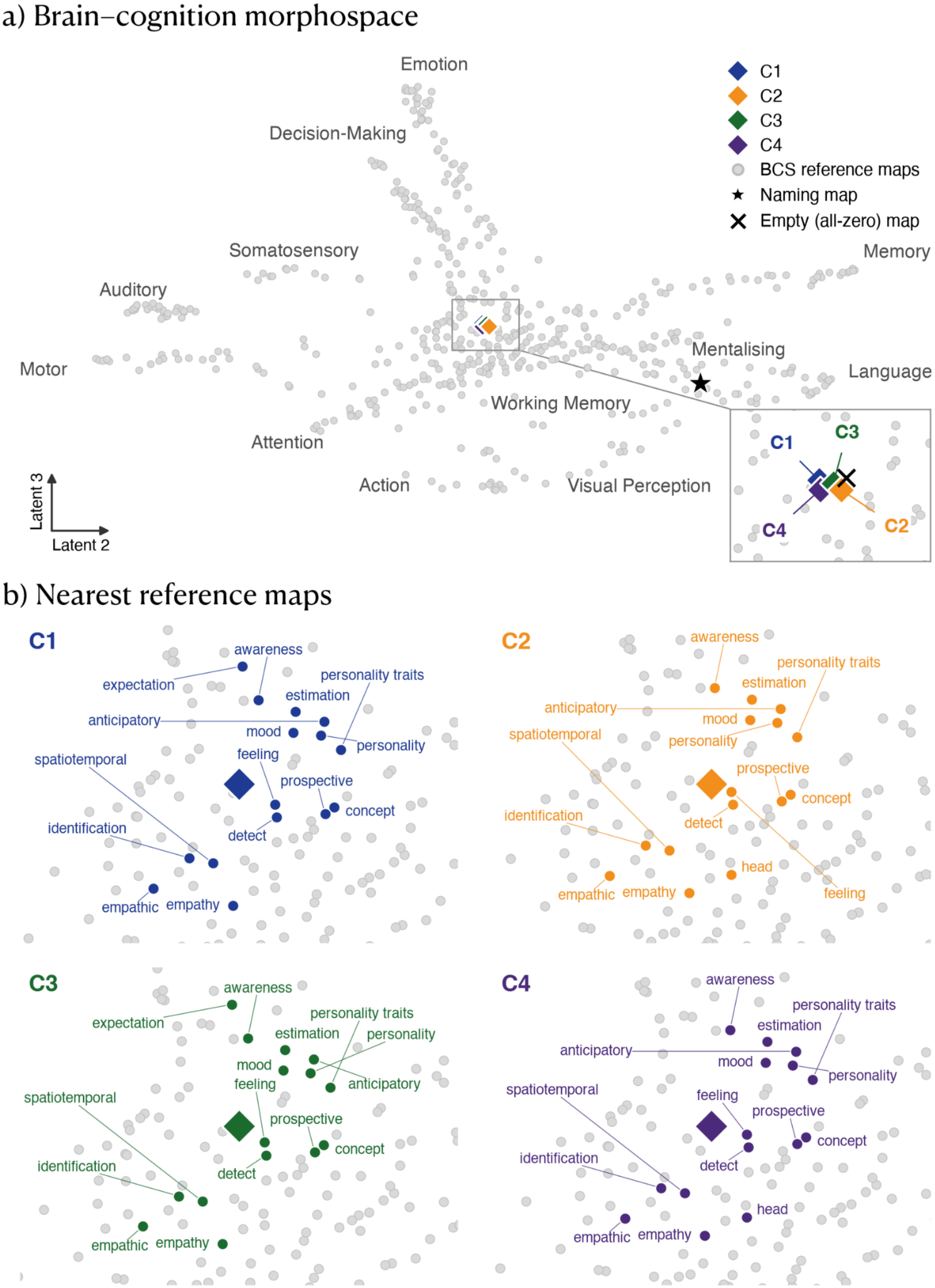
Projection of lesion-associated picture-naming loci into the brain–cognition morphospace. a, The four lesion-associated ALE clusters projected into the brain–cognition space (BCS; Pacella et al., 2024) derived from 506 Neurosynth meta-analytic maps, viewed along latent dimensions 2 and 3 of the three-dimensional embedding. Reference maps are shown in light grey; branch labels give the cognitive domains defined by Pacella et al. (2024). Diamonds mark the median position of each cluster across 100 projections: C1 (anterior temporal; dark blue), C2 (posterior temporal–inferior parietal; orange), C3 (postcentral–perisylvian; dark green), and C4 (middle frontal; dark purple). The inset magnifies the cluster region; the cross marks where an empty (all-zero) map projects. The star marks the Neurosynth *naming* reference map. b, Functional neighbourhood of each cluster: the 15 nearest reference maps, defined by Euclidean distance in the three-dimensional embedding, are highlighted and labelled in the cluster colour; all remaining reference maps are shown in light grey. Each view is centred on its cluster, and all four are drawn at the same scale.

None of the loci was close to the Neurosynth *naming* reference map (median ranks 297–306 of 506; Euclidean distance = 2.46–2.55), nor to canonical language, lexical, phonological, semantic, or speech-production maps (median ranks 441–491; Fig. S1). An empty map ranked the *naming* map similarly (300th), however, so this distance may reflect where sparse inputs project rather than a specific relationship between the loci and *naming*. The names and picture maps occupied intermediate positions (median ranks 172–178 and 232–239, respectively), equally for all four loci.

## Discussion

The present study asked how anatomically distinct lesion-associated loci for impaired picture naming relate when the same lesion evidence is examined across different levels of brain organisation. The answer depended critically on the level of investigation. In the functional morphospace, the four focal loci could not be distinguished, possibly because they were too sparse to be placed meaningfully. Term-level functional decoding gave a more differentiated view: the anterior temporal, posterior temporal-inferior parietal and postcentral loci shared a core of auditory, language and speech terms with locus-specific additions, whereas the middle frontal locus showed a distinct profile dominated by working memory and cognitive control terms. At the level of tract anatomy, however, this differentiation was substantially reduced: all four loci intersected highly similar white matter architectures spanning dorsal and ventral association pathways. Yet this convergence did not persist unchanged at the level of distributed structural consequences. Whole-brain disconnectomes were considerably more differentiated, despite retaining a restricted territory of convergence within left dorsal perisylvian white matter. Thus, the same lesion-associated phenotype appears anatomically heterogeneous at the level of lesion location, substantially convergent at the level of tract architecture, and differentiated again at the level of distributed disconnection. These findings demonstrate that the anatomical scale at which language–brain relationships are interrogated is not merely a methodological choice: it fundamentally shapes the neurobiological organisation that is observed and, consequently, the conclusions that can be drawn about how language is organised in the brain.

These findings extend rather than revise the lesion-localisation results of Piai and Eikelboom (2023). Their meta-analysis established that impaired picture naming is reproducibly associated with four spatially distinct lesion loci, including anterior temporal, posterior temporal–inferior parietal, postcentral, and middle frontal territories, with additional evidence implicating white matter within the posterior temporal–inferior parietal cluster. The present analyses preserve these four loci as the empirical starting point but ask whether their anatomical separation persists when they are characterised at other levels of brain organisation. It does not do so uniformly. The loci are differentiated by term-level functional decoding, although not within the morphospace, and their apparent anatomical separation is markedly reduced when characterised by the white matter pathways they intersect. Conversely, this tract-level convergence does not translate into equivalent whole-brain disconnection, with the four loci producing more differentiated distributed consequences despite retaining a restricted territory of common dorsal disconnection. Thus, the original observation of multiple lesion locations associated with picture-naming impairment is not contradicted; rather, its interpretation changes with the biological unit of analysis. What appears as anatomical heterogeneity in lesion space can coexist with substantial connectional convergence and differentiated network consequences.

### Contemporary neurobiological models

Contemporary neurobiological models of language have already moved substantially beyond accounts centred on individual cortical regions. Dual-stream and pathway models emphasise interactions mediated by dorsal and ventral white matter systems (Hickok & Poeppel, 2007; Friederici, 2015, 2016), the Memory, Unification, and Control framework situates linguistic operations within interactions among distributed functional components (Hagoort, 2013; Hagoort & Indefrey, 2014), and converging lesion and connectivity evidence demonstrates that language deficits depend on both cortical damage and disruption of the connections among cortical territories (Turken & Dronkers, 2011; Ivanova et al., 2016, 2021). These approaches differ substantially in their proposed functional units and anatomical organisation, but share an important departure from classical localisation: language behaviour cannot be explained by assigning individual functions to isolated cortical territories. The present findings do not challenge this network perspective; rather, they expose a problem that becomes apparent when localisation is extended to distributed systems: what constitutes the relevant biological unit of a language network?

This question is important because moving from regions to networks does not resolve the mapping between cognitive and biological organisation. Poeppel’s distinction between the “maps problem” and the “mapping problem” highlighted the difficulty of identifying appropriate neural units and establishing principled mappings between those units and linguistic computations (Poeppel, 2012; Embick & Poeppel, 2015). More generally, recent arguments against treating cortical areas as the privileged units of functional organisation emphasise that areas, connectivity, distributed networks, and gradients can provide different and potentially non-convergent descriptions of brain organisation (Hayden et al., 2026). Our results provide an empirical demonstration of this problem within the neurobiology of language. The relationship among the same four lesion-associated loci changed according to the anatomical representation used: separation in lesion space gave way to strong convergence in tract architecture, followed by renewed differentiation in distributed disconnection. Thus, “the language network” cannot be assumed to constitute the same biological object when defined by cortical location, structural pathways, functional similarity, or the distributed consequences of perturbation.

### The localisation of function is not the localisation of dysfunction

A particularly informative dissociation emerged between the behavioural phenotype used to identify the lesion loci and their organisation within normative functional space. All four loci were identified because damage at these locations was reproducibly associated with impaired picture naming, yet their functional profiles did not simply recapitulate the normative meta-analytic representation of naming. In the morphospace, the *naming* map was distant from all four loci, but no more so than from an empty map, so this distance may not be informative. Term-level decoding gave the same result for the term itself: *naming* was not among the top 20 terms of any locus (ranked as 31st for the postcentral locus, 64th for the middle frontal locus, and below 300th for the other two). Naming-related terms were, however, among the top terms of individual loci: *semantic* for the anterior temporal locus, *lexical*, *semantic* and *speech production* for the posterior temporal-inferior parietal locus and *speech production* for the postcentral locus. At the same time, term-level decoding showed that the loci did not share a single functional profile. Thus, anatomical locations at which damage compromises the same behaviour need not reproduce either the normative functional topography of that behaviour or a common functional organisation among themselves.

Term-level functional decoding might give a complementary view on how each of these territories contributes to naming. The anterior temporal, posterior temporal-inferior parietal and postcentral loci shared a core of auditory, language and speech terms, which might be related to the fact that all three lie within the perisylvian territory supporting spoken language, but each was set apart by terms pointing to different processing demands. In the anterior temporal locus these terms were semantic and comprehension terms together with autobiographical memory and affect, consistent with this territory’s role in representing the conceptual knowledge from which a object-word is retrieved (Lambon Ralph et al., 2017). In the posterior temporal-inferior parietal locus they were lexical and phonological terms, matching the proposed role of mid to posterior temporal cortex in linking semantic concepts to word forms (Indefrey & Levelt, 2004). The postcentral locus had the strongest associations of the analysis and most sensorimotor-related terms (somatosensory, primary motor, sensorimotor, pain), in line with the sensory and motor control needed to articulate and monitor the spoken word (Hickok, 2012). Damage at loci whose profiles differ in this way may therefore produce the same naming failure because each could interrupt a different contribution to a process that depends on all of them. The middle frontal locus differed more fundamentally: its profile was dominated by working memory and cognitive control terms and showed lower correlation values with those of the other loci (Spearman ρ = -0.5 to 0.5, against ρ = 0.28 to 0.33 among the other three). These terms describe operations such as preparing a response, holding it in working memory, and meeting task demands. Any demanding task requires them, but they are also needed in naming, where a target word must be selected among competing candidates and kept ready for production. The locus lies in the left middle frontal gyrus (peaks in BA 9, 10 and 46; Piai & Eikelboom, 2023), a region recruited across diverse cognitive demands (Duncan & Owen, 2000). Lesion-based modelling of picture naming has likewise linked prefrontal regions, including the middle frontal gyrus, to the efficiency of semantic-lexical processing, attributed to attentional or working-memory control over semantic representations (Dell et al., 2013). Left middle and inferior frontal cortices have also been implicated in semantic processing during word retrieval (Price, 2012; Yu et al., 2025), as has the inferior frontal gyrus in semantic control (Thompson-Schill et al., 1997; Jackson, 2021), so this specific locus may contribute to naming through control over lexical-semantic information and not through domain-general control alone. Functional decoding cannot distinguish these possibilities. The morphospace did not distinguish the loci: all four shared most of their nearest reference maps (e.g. *feeling*, *concept*, *awareness*, and *personality traits*), none of which appeared among the decoded terms. As the clusters projected close to the position of an empty map, this convergence may reflect the sparsity of the input rather than a shared functional organisation (see Limitations), and the functional differences between the loci were resolved by term-level decoding. The dissociation between the behavioural phenotype and normative functional maps reflects a fundamental asymmetry between the localisation of function and the localisation of dysfunction. Functional neuroimaging identifies territories whose activity covaries with task performance in the intact brain, whereas lesion evidence identifies locations at which perturbation is associated with behavioural failure. These are not inverse measurements of the same biological organisation. Degeneracy provides one reason why: the same behavioural outcome can be supported by different structural configurations, while perturbations to different components of a distributed system can produce similar behavioural consequences (Price & Friston, 2002; Friston & Price, 2011). Distributed processing creates an additional inferential problem for lesion mapping, because a lesion–deficit association may identify only a subset of the locations whose disruption can compromise the behaviour (Gajardo-Vidal et al., 2018). Lesion localisation should therefore be interpreted as evidence about where perturbation is consequential for a function, rather than as a direct anatomical map of where that function resides.

### Psycholinguistic decomposition does not imply biological decomposition

Picture naming is itself a composite behaviour. Producing the name of a pictured object requires transformations from visual and conceptual representations through lexical retrieval and phonological encoding to articulatory planning and execution (Levelt et al., 1999; Indefrey & Levelt, 2004; Indefrey, 2011). Neuropsychological studies have correspondingly demonstrated dissociable semantic, lexical, and phonological sources of naming impairment, while lesion studies have associated variation in these processes with partly differentiated cortical and white matter substrates (Baldo et al., 2013; Schwartz et al., 2012; Harvey & Schnur, 2015; Mirman et al., 2015). It is therefore tempting to interpret spatially distinct lesion loci associated with impaired naming as the anatomical counterparts of different component processes within this psycholinguistic architecture. Piai and Eikelboom (2023) already emphasised that the distributed lesion pattern challenges a simple localisation of picture naming. Our findings further caution against interpreting the spatially distinct loci as anatomical counterparts of different component processes. The four lesion loci were anatomically distinct at the cortical level, but anatomical separation did not translate into a one-to-one functional separation: the term-level profiles overlapped in a shared auditory–language–speech core. Conversely, the four loci converged strikingly when described by the white matter pathways they intersected. Thus, neither lesion location nor functional differentiation provides a simple anatomical partition of the component processes required for naming. Term-level functional decoding refined this picture without restoring a one-to-one mapping. Semantic terms characterised the anterior temporal locus, lexical and phonological terms the posterior temporal-inferior parietal locus, and sensorimotor terms the postcentral locus, but these profiles overlapped in a shared auditory-language-speech core, so no locus was associated with a single component process. This is consistent with multivariate lesion work showing that apparently separable language deficits emerge from distributed and partly overlapping neural systems rather than from an isomorphic mapping between cognitive components and individual brain regions (Mirman et al., 2015; Matchin et al., 2022). Psycholinguistic decomposition and biological decomposition are therefore not equivalent operations. Distinguishing the computations required for naming does not entail that the brain implements those computations in anatomically separable substrates. This distinction also changes how the common behavioural endpoint should be interpreted. Impaired picture naming does not require that the same biological component has failed in every individual or at every lesion location. Different perturbations may enter the naming system at different points yet propagate through overlapping structural architectures to produce a similar observable deficit. Such many-to-one mappings are expected in degenerate biological systems, in which structurally different configurations can support the same function and disruption of different components can consequently produce similar behavioural outcomes (Price & Friston, 2002). In aphasia, distributed lesion–deficit relationships similarly demonstrate that a common impairment can arise from damage to different elements of the system and that the anatomy identified depends partly on how the behavioural phenotype itself is defined (Gajardo-Vidal et al., 2018). The four lesion loci should, therefore, not be treated as four alternative “centres” for naming, nor can they be matched to four discrete stages of the naming process. They are better understood as distinct points of vulnerability within a distributed biological architecture capable of producing a common behavioural phenotype through different perturbations.

### Shared tract architecture does not imply a single language pathway

The strongest convergence among the four lesion-associated loci emerged at the level of direct tract anatomy. Despite their spatial separation and distinct term-level functional profiles, the loci intersected remarkably similar white matter profiles. This convergence was not restricted to a single pathway: it encompassed dorsal and ventral association systems, including the arcuate fasciculus, superior longitudinal fasciculus, inferior fronto-occipital fasciculus, inferior longitudinal fasciculus, and uncinate fasciculus, alongside differences in the relative involvement of individual pathways. This accords with lesion and tractography evidence showing that successful naming depends on a distributed connectional architecture rather than on a single cortical territory or white matter tract (Baldo et al., 2013; Harvey & Schnur, 2015; Ivanova et al., 2016, 2021). The striking similarity of the tract profiles, therefore, identifies a level of biological organisation at which anatomically distinct lesion loci associated with the same behavioural phenotype substantially converge.

This result also qualifies a straightforward anatomical interpretation of dorsal–ventral models of language. Dual-stream accounts have provided an influential framework for distinguishing large-scale pathways supporting partly different linguistic operations, although models differ in the precise functions and anatomical boundaries assigned to the streams (Hickok & Poeppel, 2007; Saur et al., 2008; Friederici, 2012, 2015). Our results do not argue against such functional distinctions. Rather, the lesion-associated tract profiles did not segregate into discrete dorsal and ventral configurations: pathways conventionally assigned to both systems were jointly implicated across loci. Moreover, even distinctions between individual pathways within these systems should not necessarily be interpreted as independent anatomical divisions. Within the dorsal system, for example, the anterior segment of the arcuate fasciculus and SLF III share substantial portions of their central white matter trajectory, whereas their cortical terminations are more differentiated; their apparent separation also depends partly on the anatomical definitions and tractography methods used to reconstruct them (Forkel et al., 2022b). Named tracts can therefore provide useful anatomical descriptions without necessarily constituting independent biological units. Convergence across nominally distinct pathways may partly reflect shared connectional territory that is partitioned differently by different anatomical classification schemes. Functional distinctions between streams or individual tract labels should therefore not be assumed to imply anatomically independent substrates, particularly when the unit of analysis shifts from cortical territories to the trajectories and intersections of white matter pathways. This is consistent with connectional accounts in which language emerges from interactions among multiple cortical territories through partially overlapping structural systems (Catani & Mesulam, 2008; Turken & Dronkers, 2011; Forkel et al., 2022b).

### Shared tract architecture does not imply equivalent network disruption

The convergence observed at the level of tract anatomy did not extend straightforwardly to the distributed consequences of damage. Whereas the four loci showed highly similar tract profiles, their predicted whole-brain disconnectomes were substantially more differentiated. Pairwise similarity across the tract profiles ranged from .69 to .99, compared with .26 to .65 for the continuous disconnectome maps. Thus, lesions can intersect broadly similar sets of white matter pathways while nevertheless producing markedly different patterns of distributed disconnection. This distinction is important because tract identity captures which anatomical pathways are affected, whereas a disconnectome additionally reflects where along those pathways the perturbation occurs and, consequently, which remote territories are likely to become disconnected. The position of damage within a connectional system therefore carries information that is lost when structural anatomy is reduced to the presence or absence of involvement of a named tract.

This result is consistent with a broader shift from lesion location towards lesion-network approaches, which have shown that the behavioural consequences of focal damage can depend on distributed network disruption, remote effects, and disconnection rather than on the damaged tissue alone (Carrera & Tononi, 2014; Salvalaggio et al., 2020; Bowren et al., 2022). It also extends connectional approaches to aphasia, in which structural disconnection can explain language impairment beyond cortical lesion location and lesion volume (Turken & Dronkers, 2011; Ivanova et al., 2016; Forkel & Catani, 2018). Our findings add an important qualification, namely that identifying a common set of affected pathways is not sufficient to infer a common network lesion. Anatomically distinct perturbations of the same white matter architecture can propagate through that architecture differently, producing distinct distributed consequences. In this sense, the relevant biological unit is not necessarily the tract itself, but the particular configuration of connections rendered unavailable by damage at a given position within the system.

Nevertheless, the disconnectomes were not entirely idiosyncratic. Across otherwise differentiated patterns of predicted disconnection, a restricted territory of four-way convergence remained within left dorsal perisylvian white matter, with the strongest overlap occurring in territory attributed to the long arcuate fasciculus and SLF II/III. This convergence is compatible with the established importance of dorsal pathways for aspects of phonological retrieval and speech production (Schwartz et al., 2012; Ivanova et al., 2021), but its interpretation requires caution. Given the anatomical overlap among pathways in this territory, and the broader differences among the four disconnectomes, the common territory should not be interpreted as a newly localised substrate for picture naming. Rather, it identifies a region of shared structural vulnerability: a connectional territory that can be affected by anatomically different lesions associated with the same behavioural phenotype. Convergence of structural consequence is therefore not equivalent to convergence of function. A common point of network disruption can contribute to a shared deficit without implying that the territory itself implements the cognitive operation whose failure is observed.

### Defining the language network across levels of organisation

The present findings also raise a broader question about what constitutes a language network. Different approaches have defined such networks through functional co-activation, functional selectivity, anatomical connectivity, or the consequences of focal damage, but these criteria need not identify equivalent biological units. This issue is particularly relevant to proposals that the functionally defined core language network constitutes a natural kind, based on its selectivity for language, internal functional coherence, and distinction from neighbouring perceptual, motor, and domain-general systems (Fedorenko et al., 2024). Such evidence provides a principled basis for identifying a coherent functional system, but leaves open whether the same system emerges when language organisation is partitioned according to structural anatomy or lesion vulnerability. Our findings suggest that it does not necessarily do so: the same lesion-associated phenotype was organised differently depending on whether the underlying biology was characterised by lesion location, functional similarity, tract anatomy, or distributed structural disconnection.

This reflects a broader problem in how biological systems are partitioned. The brain can be subdivided according to macroanatomical landmarks and atlas-based regions (Rolls et al., 2020), multimodal cortical features (Glasser et al., 2016), intrinsic functional connectivity (Schaefer et al., 2018), cytoarchitecture (Amunts & Zilles, 2015), receptor architecture (Zilles & Palomero-Gallagher, 2017; Palomero-Gallagher & Zilles, 2018), or represented as continuous dimensions of macroscale organisation rather than discrete parcels (Margulies et al., 2016). These different principles provide complementary descriptions of brain organisation, but their resulting boundaries and organisational units need not coincide (Hayden et al., 2026). For the neurobiology of language, the problem extends beyond how the brain is partitioned to the level at which explanation is sought. Fitz and colleagues (2024) argue that language processing must ultimately be related to its neurobiological implementation across spatial scales, from cellular and synaptic processes to brain regions and large-scale networks. Together, these perspectives suggest that there is no single privileged biological description of language organisation: the relevant description depends on both the phenomenon to be explained and the scale at which its biological implementation is interrogated. This shifts the question from which description reveals *the* language network to which level of biological organisation is informative for a particular explanatory problem. Functional selectivity, cortical anatomy, tract architecture, lesion vulnerability, and distributed disconnection provide different criteria for describing the organisation of language in the brain, and there is no requirement that they produce identical boundaries. This also returns to the mapping problem articulated by Poeppel (2012). Explanatory progress depends not only on establishing relationships between linguistic functions and the brain, but also on identifying the biological units at which those relationships become meaningful. The present results show that this mapping problem persists even within neuroanatomical description: changing the unit from lesion location to tract architecture and distributed disconnection changes whether the same lesion-associated phenotype appears convergent or differentiated. The language network may therefore be better conceived as a multilevel biological system whose organisation is expressed differently across scales, rather than as a single partition whose boundaries remain invariant across methods and levels of description.

### Limitations and future directions

Several limitations follow from the use of normative data to extend the original lesion meta-analysis. The functional morphospace, functional decoding, tract anatomy, and disconnectome analyses provide estimates of the organisation associated with the lesion-derived loci rather than measurements obtained from the individuals contributing to the original studies. They therefore cannot capture inter-individual variability in functional organisation, white matter anatomy, or lesion-induced disconnection, which may be particularly consequential for the cortical terminations and relative contributions of white matter pathways (Forkel et al., 2022b; Thiebaut de Schotten & Forkel, 2022; Forkel et al., 2026). Similarly, the original loci represent meta-analytic convergence across heterogeneous studies, lesions, behavioural assessments, and stages of recovery. The present analyses should therefore be interpreted as identifying group-level organisational principles rather than reconstructing a patient-level causal sequence from lesion location through disconnection to behavioural impairment. Future multimodal studies combining individual lesion anatomy, structural connectivity, and detailed behavioural phenotyping will be required to determine why similar lesions produce different consequences across individuals. For example, it would be interesting to examine whether patients with similar naming accuracy, but different error profiles (e.g., semantic vs phonological errors) show distinct patterns of structural disconnection. The functional analyses additionally characterise the normative functional context of lesion-associated locations rather than functional organisation after injury. Lesions can alter activity and connectivity in structurally intact regions through diaschisis and subsequent reorganisation (Carrera & Tononi, 2014; Corbetta et al., 2018). The observed relationship between lesion-derived loci and normative functional representations should therefore not be interpreted as describing the functional organisation of the damaged brain. Rather, it establishes how locations at which damage is associated with impaired naming relate to functional organisation in the intact brain. Moreover, the construction of the morphospace may limit its use with focal lesion data. The space was built from, and validated with, distributed whole-brain meta-analytic activation maps (Pacella et al., 2024), and positions each map according to its pattern across 440 parcels. The lesion-derived loci, by contrast, covered only 2–7 parcels each, and all four projected close to the position of an empty map. This suggests that their shared position may reflect the sparsity of the input rather than a common functional neighbourhood. Term-level functional decoding additionally inherits the limits of reverse inference from meta-analysis databases (Poldrack, 2011): the z-scores index how selectively a term is reported among studies with activation in a region, depend on the Neurosynth vocabulary and on how often each region is reported, and include terms that describe experimental paradigms rather than single cognitive functions. The profiles should therefore be read as a descriptive functional context for each locus, not as evidence for the function of the damaged tissue. Longitudinal patient-level studies will be necessary to determine how these multilevel relationships change following injury and recovery. From a clinical perspective, such studies could also investigate whether initial patterns of structural disconnection provide prognostic information about naming recovery beyond that provided by baseline naming performance.

## Conclusion

The organisation of a common behavioural deficit changed according to the biological level at which it was interrogated. Anatomically distinct lesion loci showed distinct term-level functional profiles, converged strongly in tract architecture, and differentiated again in their distributed structural consequences. Convergence at one level, therefore, does not imply convergence at another. A neurobiology of language must consequently move beyond asking where a function is located to ask at which level of biological organisation the relationship between brain and behaviour becomes explanatory. Language may be better understood as emerging from a multilevel, distributed, and individually variable biological system.

## Acknowledgements

The authors would like to thank the members of the Clinical Neuroanatomy of Language research group, in particular Pedro Alves, for critical feedback throughout this project. The authors thank Valentina Pacella for her morphospace support and Nicolas Karpi for input.

## Data availability

The data analysed in this study are openly available: the ALE meta-analysis results of Piai and Eikelboom (2023) from the authors’ Open Science Framework repository (https://osf.io/8xtp9/), the brain–cognition morphospace model of Pacella et al. (2024) from https://github.com/vale-pak/BCS, and Neurosynth (version 7) via NiMARE (Salo et al., 2023).

## Code availability

The code for the functional decoding (Fig. 5, Fig. S2) and the morphospace projection (Fig. 6, Fig. S1), including the recovery of the morphospace feature order and the original software environment, is available at https://github.com/irenebellin/picture-naming under the MIT licence, and will be made public upon publication.

Tract-level and disconnectome analyses used the openly available BCBtoolkit (Tractotron; Foulon et al., 2018) and Functionnectome (QuickDisco; Nozais et al., 2021) software with the settings described in the Methods.

## Author Contribution

I.B. conducted the primary analyses, code development, methodology, and generated the visualisations and interpretation of the findings. A.N.P. ran the disconnectome analyses and the visualisation. L.D. conducted the functional decoding analyses and developed the code. S.J.F. conceived the study, secured funding and provided overall supervision and project administration. All authors contributed to writing the original manuscript and to its subsequent review and editing, and approved the final version.

## AI statement

Large language models (LLMs) were used to check grammar and references and to assist with checking analysis and figure code. The authors reviewed, verified, and edited all outputs, checked the final version of the manuscript, and take full responsibility for its content.

## Supplementary Materials

**Table S1.**
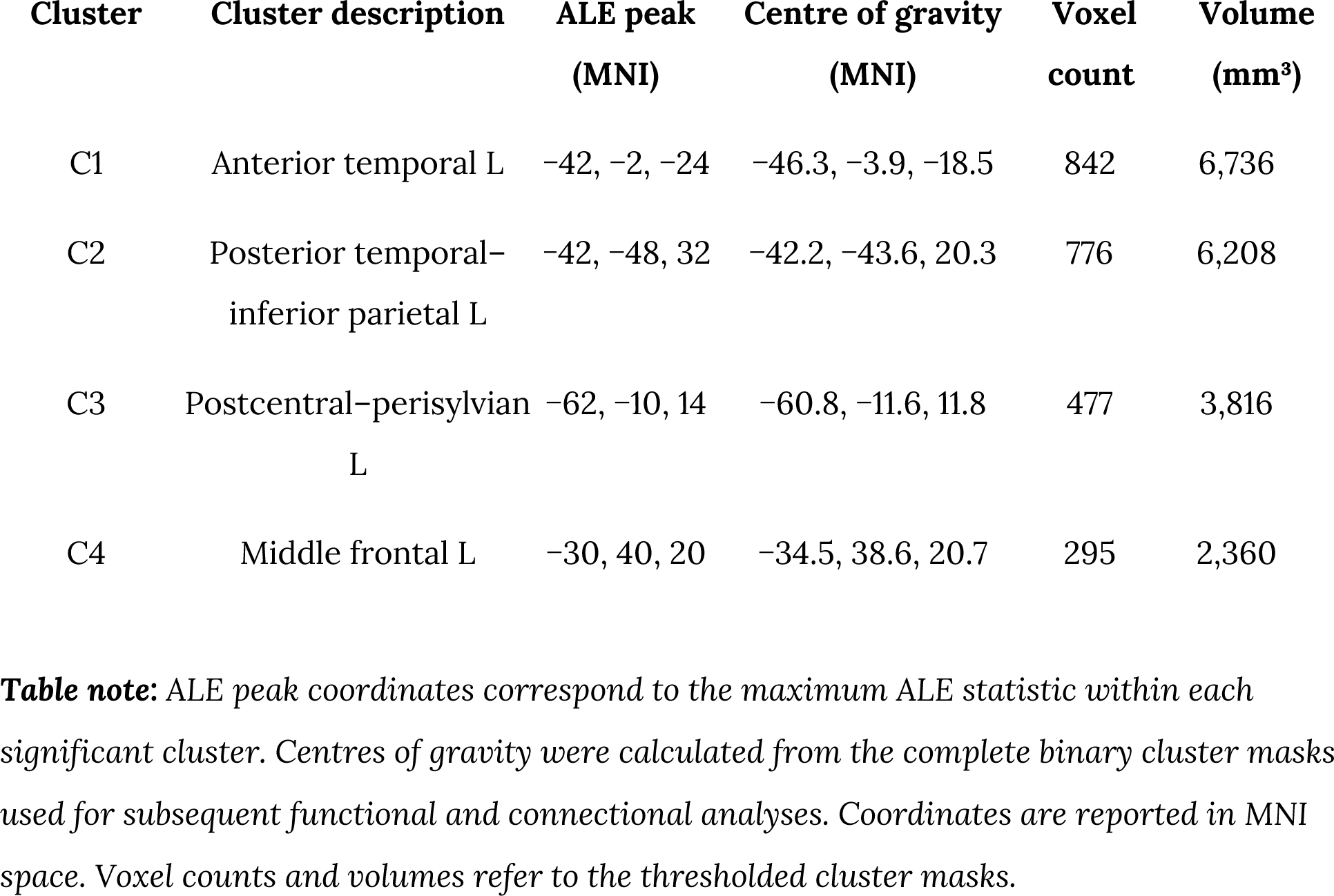
Lesion-associated loci from the picture-naming ALE meta-analysis.

**Table S2.**
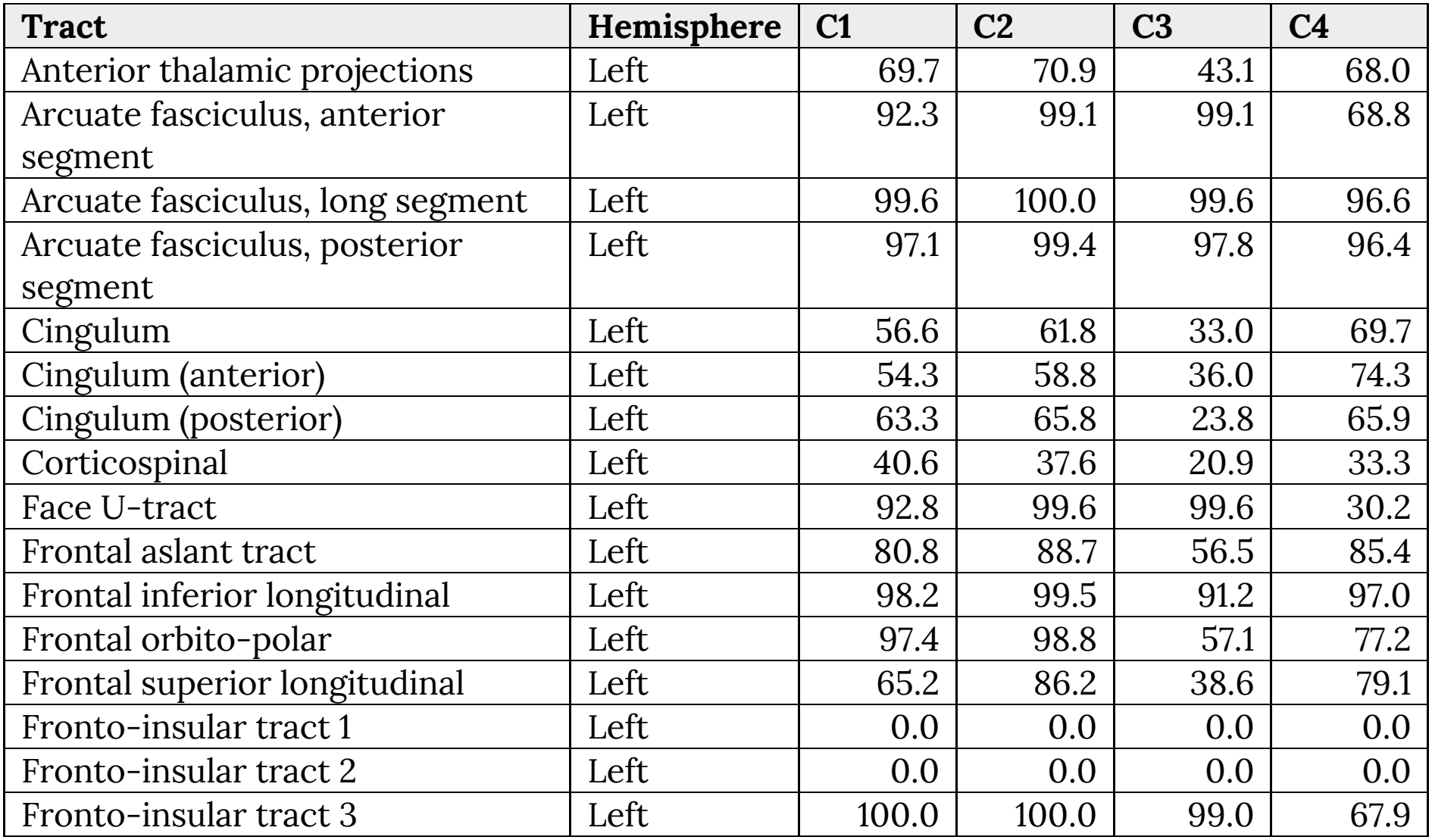
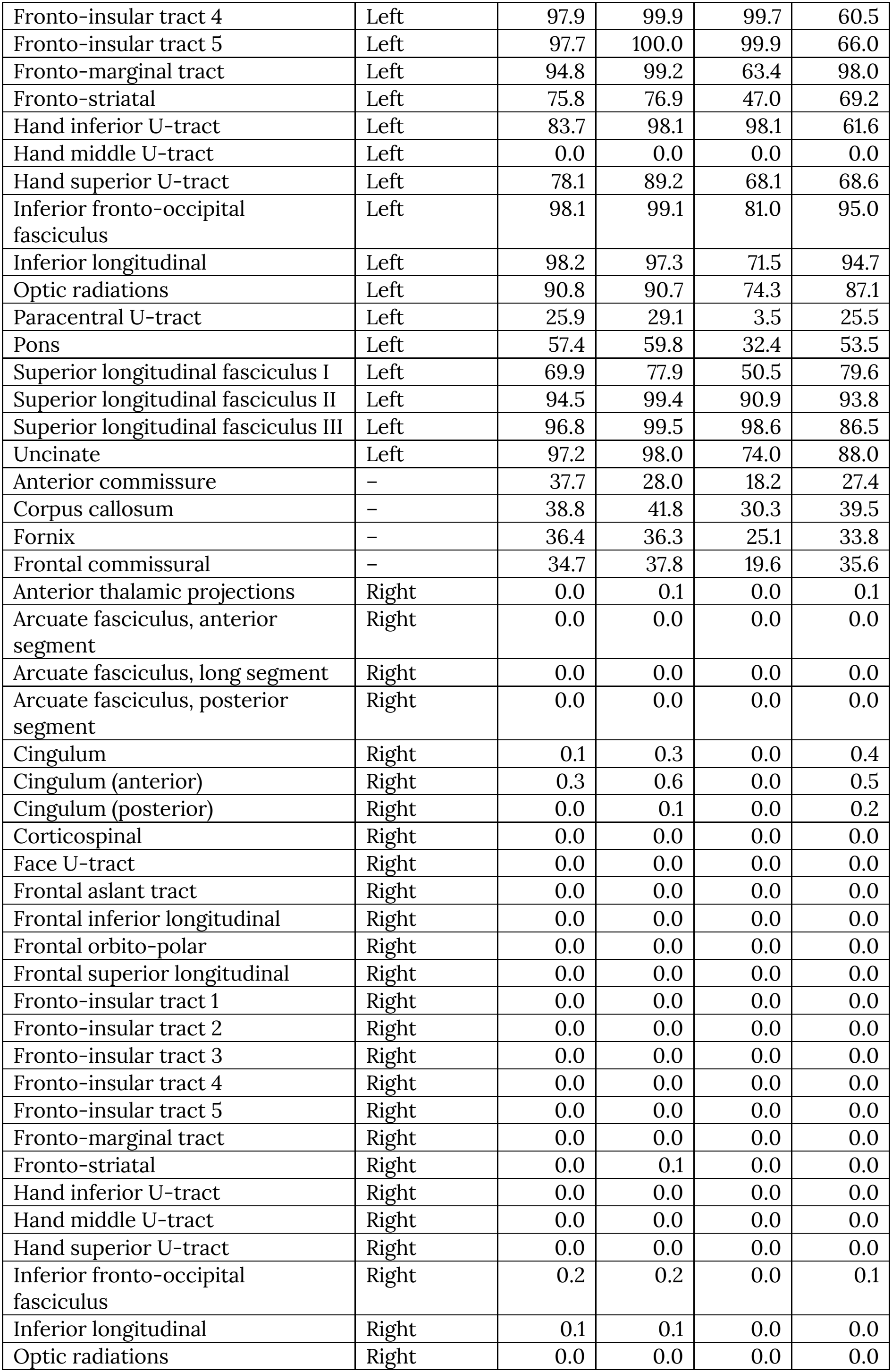
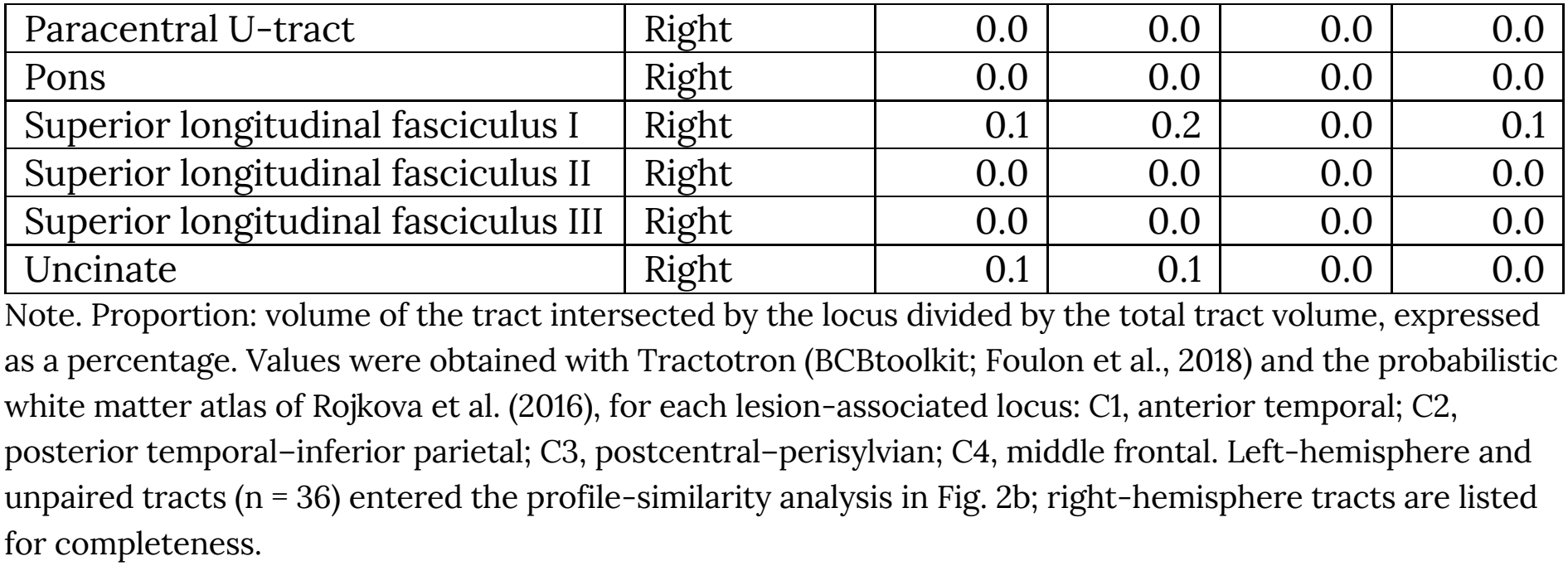
Tractotron proportion of tract damage (%)

**Table S3.**
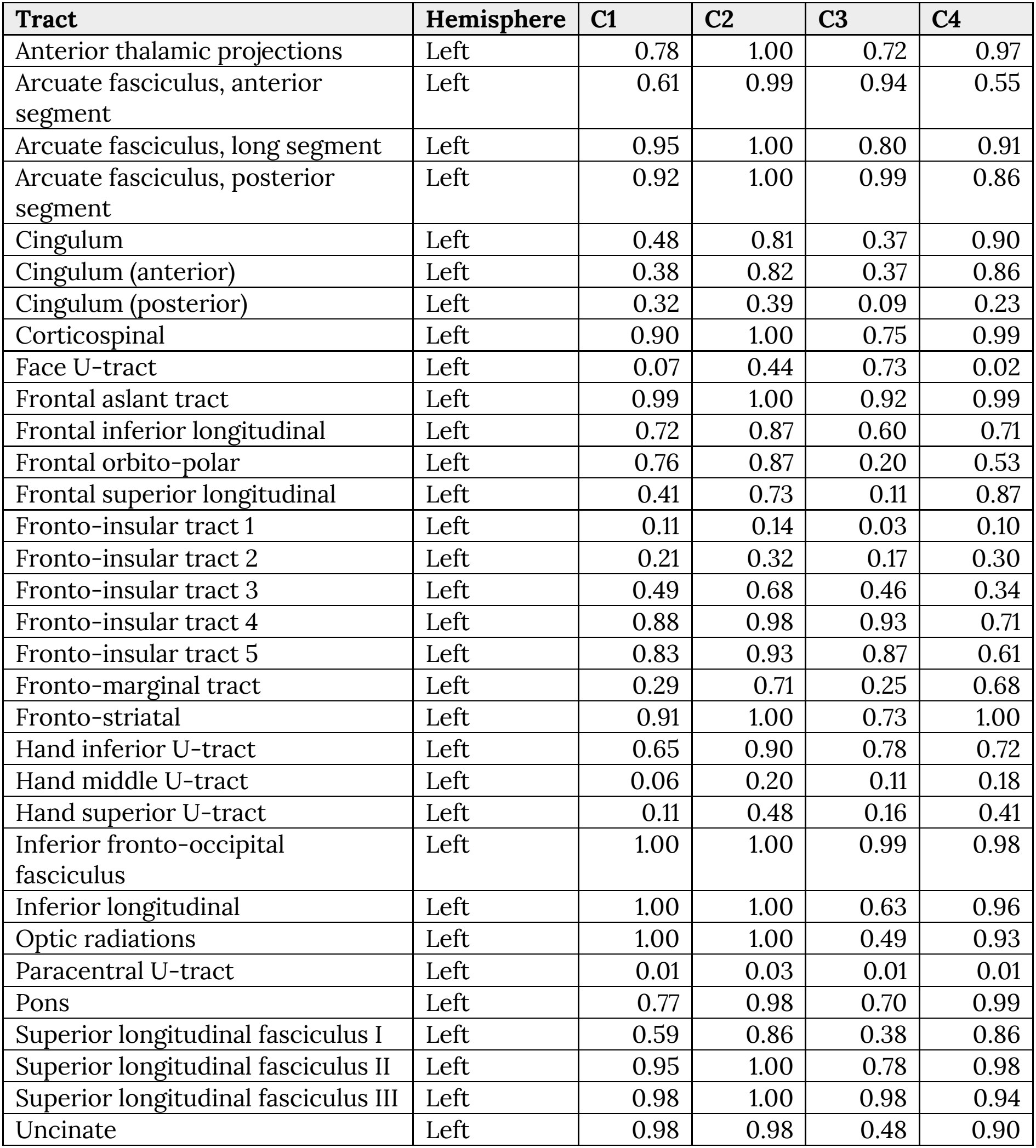
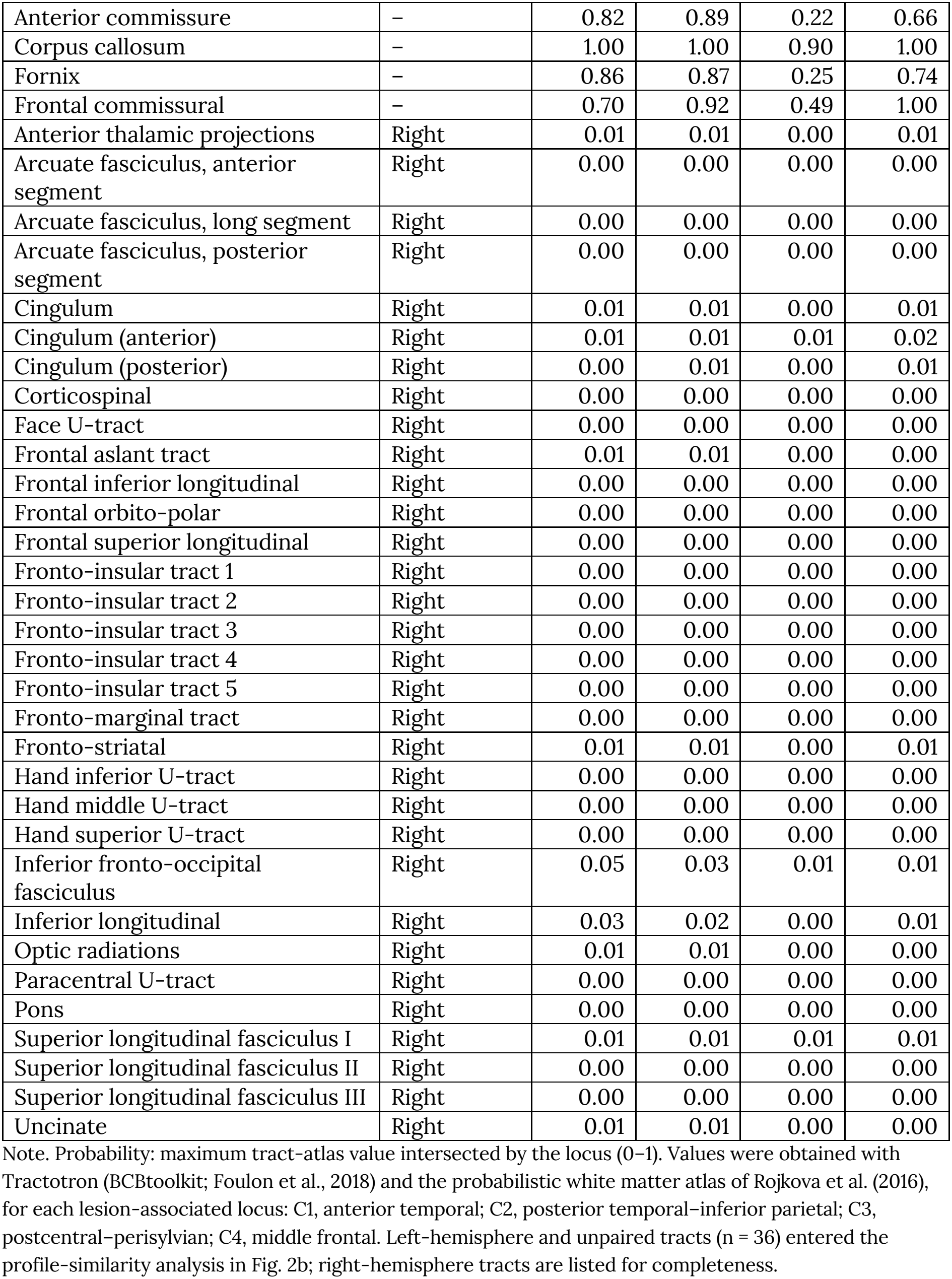
Tractotron probability of tract damage.

**Table S4.**
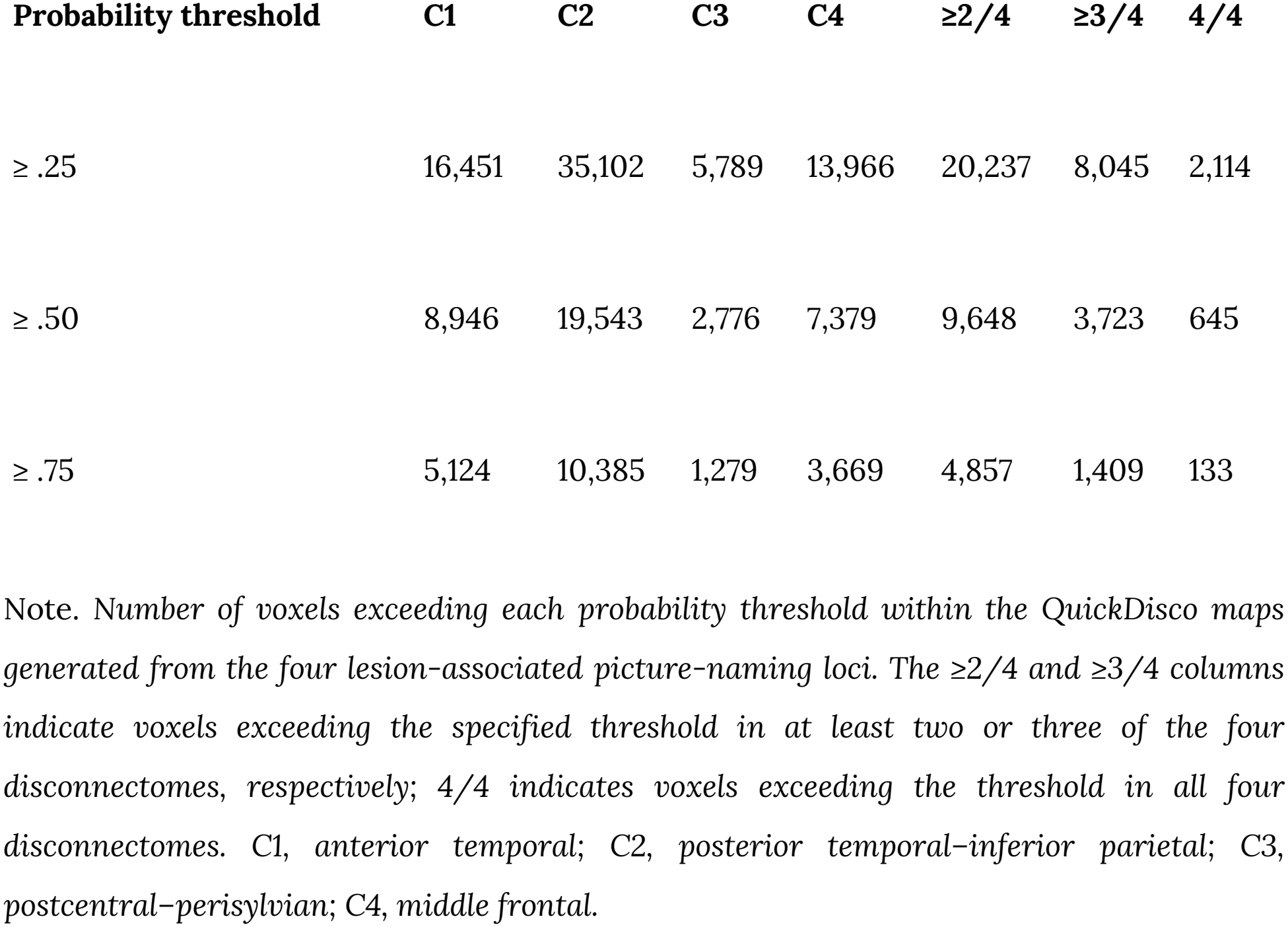
Sensitivity of spatial overlap among predicted disconnectomes across probability thresholds.

**Supplementary Figure S1.**
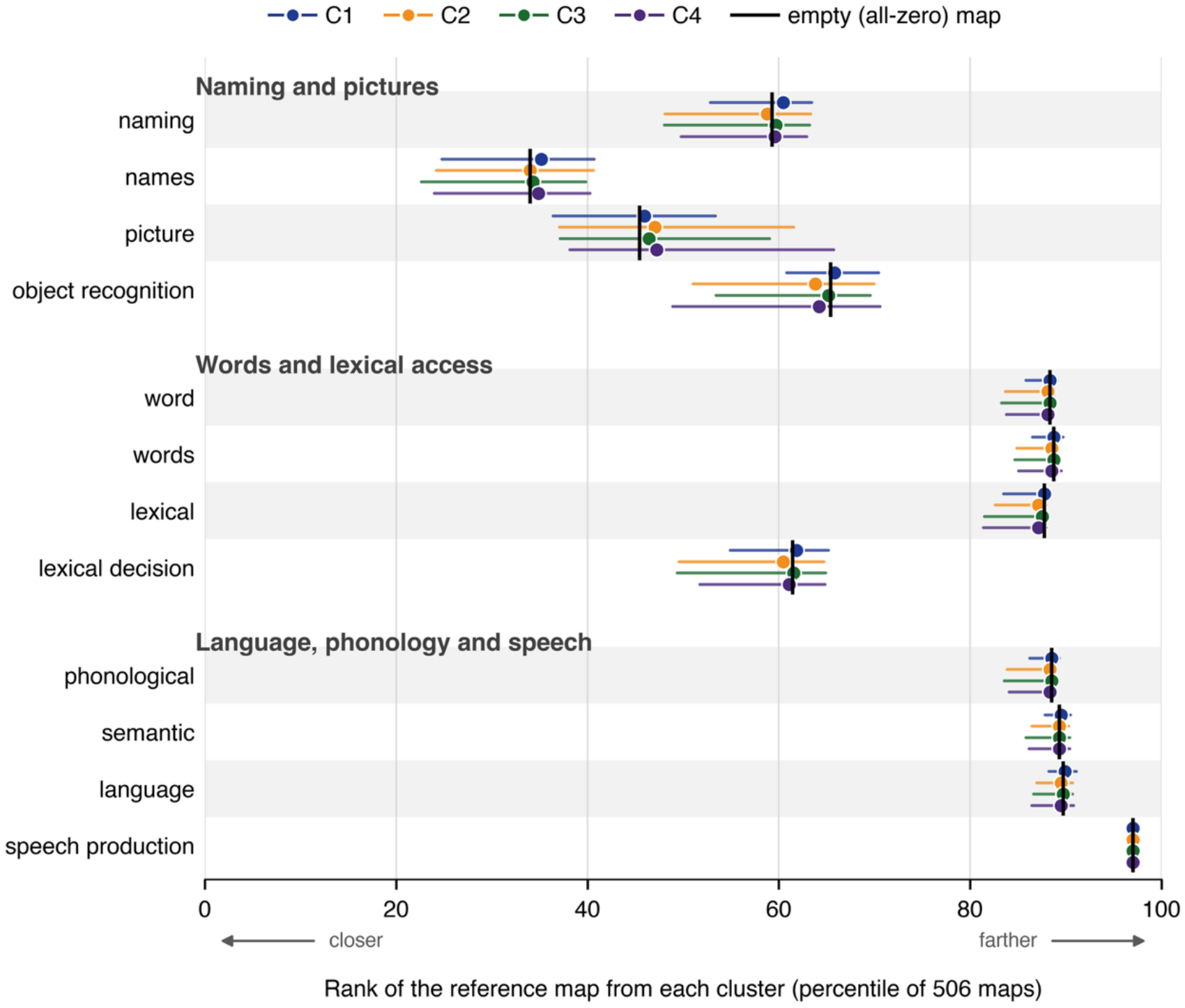
Rank of naming- and language-related reference maps relative to each lesion-derived projection. For each of the four lesion-associated ALE clusters (C1, anterior temporal; C2, posterior temporal–inferior parietal; C3, postcentral–perisylvian; C4, middle frontal), the Euclidean distances from the projected position to all 506 brain–cognition space (BCS) reference maps were ranked, and the rank of selected Neurosynth reference maps is expressed as a percentile (lower = closer). Points show medians and lines the 2.5th–97.5th percentile range across 100 projections; black bars mark the rank of each reference map from the position of an empty (all-zero) map. Reference maps are grouped by domain. All four clusters ranked each reference map similarly, and no differently from an empty map: the names map was comparatively close (about the 35th percentile) and the naming map intermediate (about the 60th percentile), whereas lexical, phonological, semantic, language, and speech-production maps were distant (88th–97th percentiles).

**Table S5.**
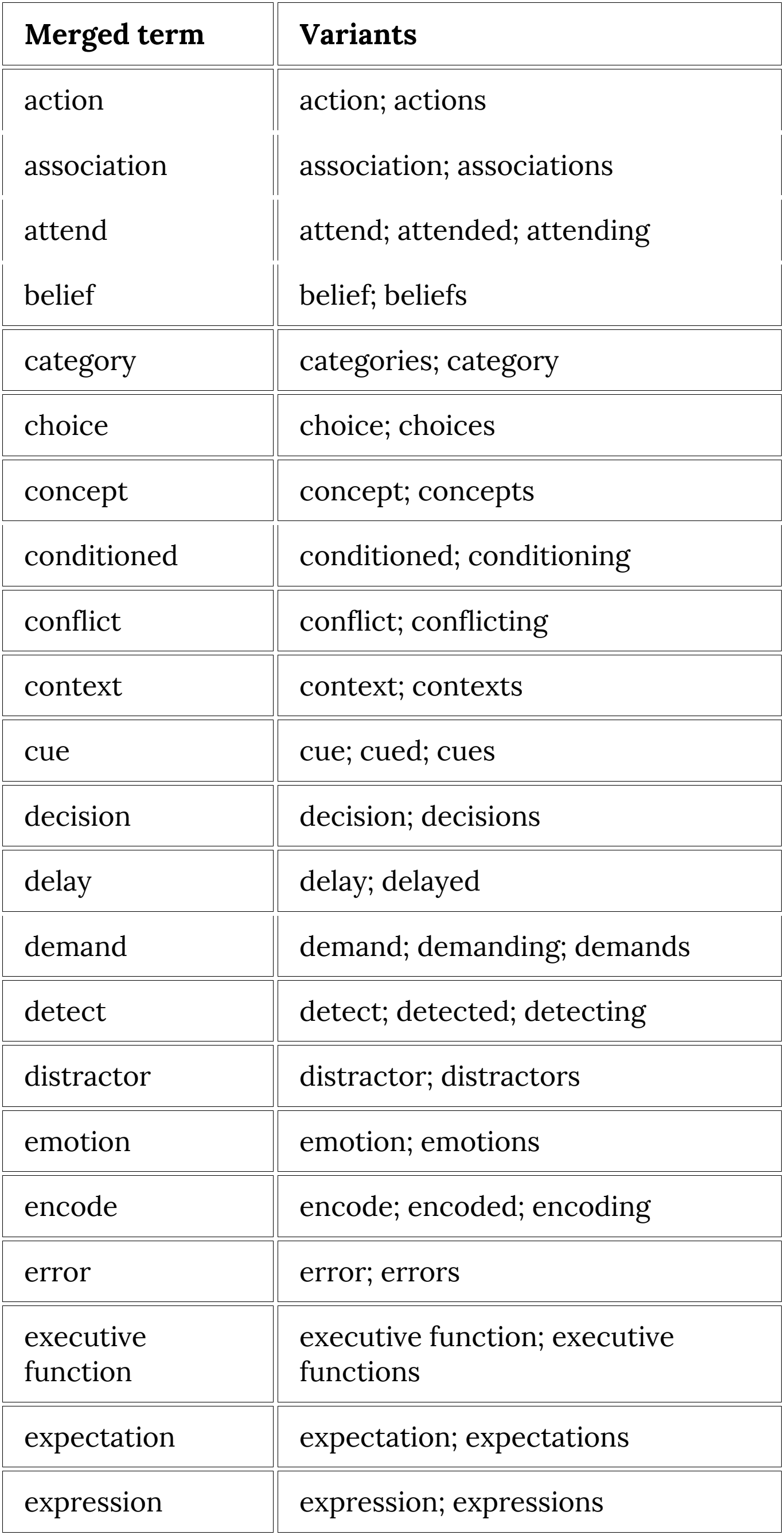
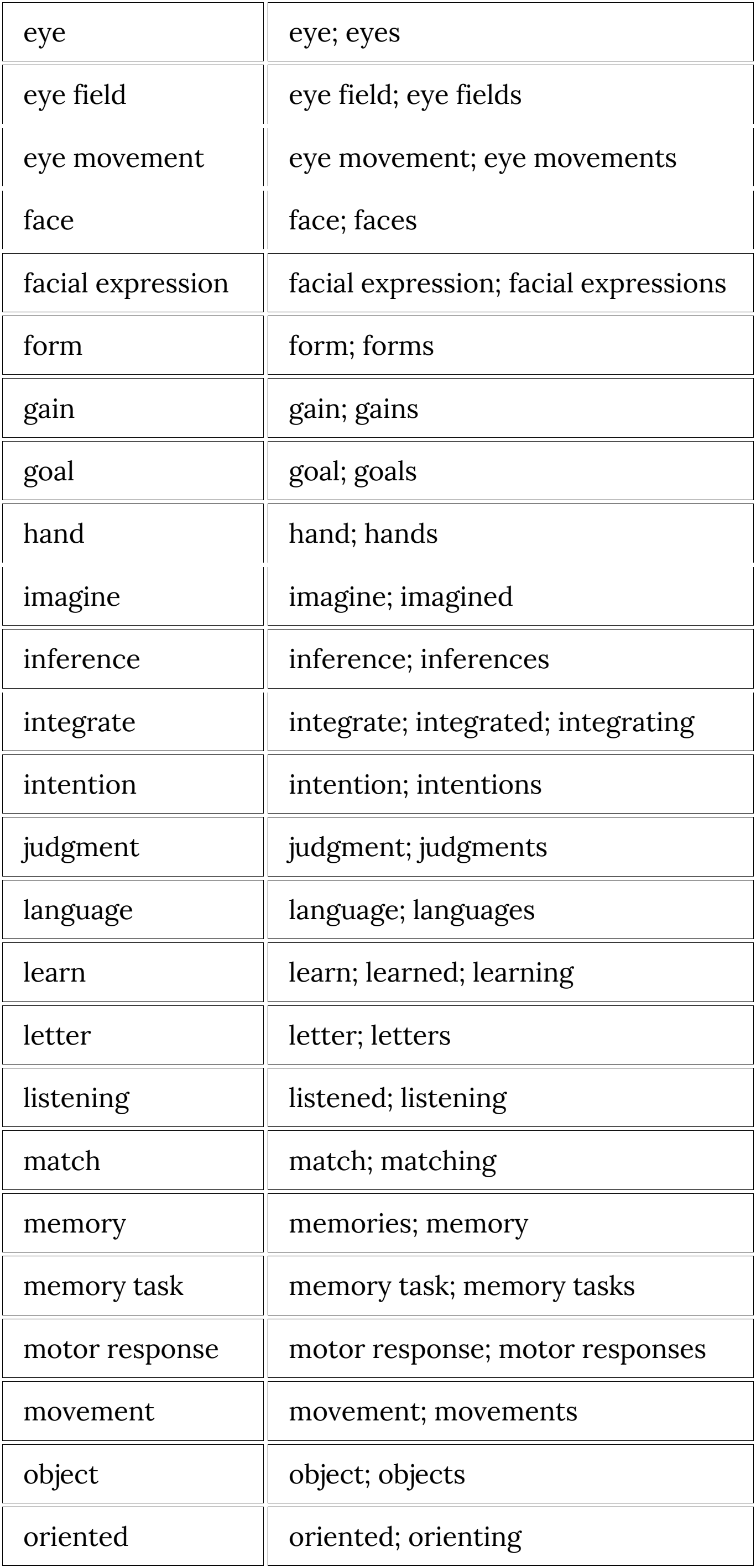
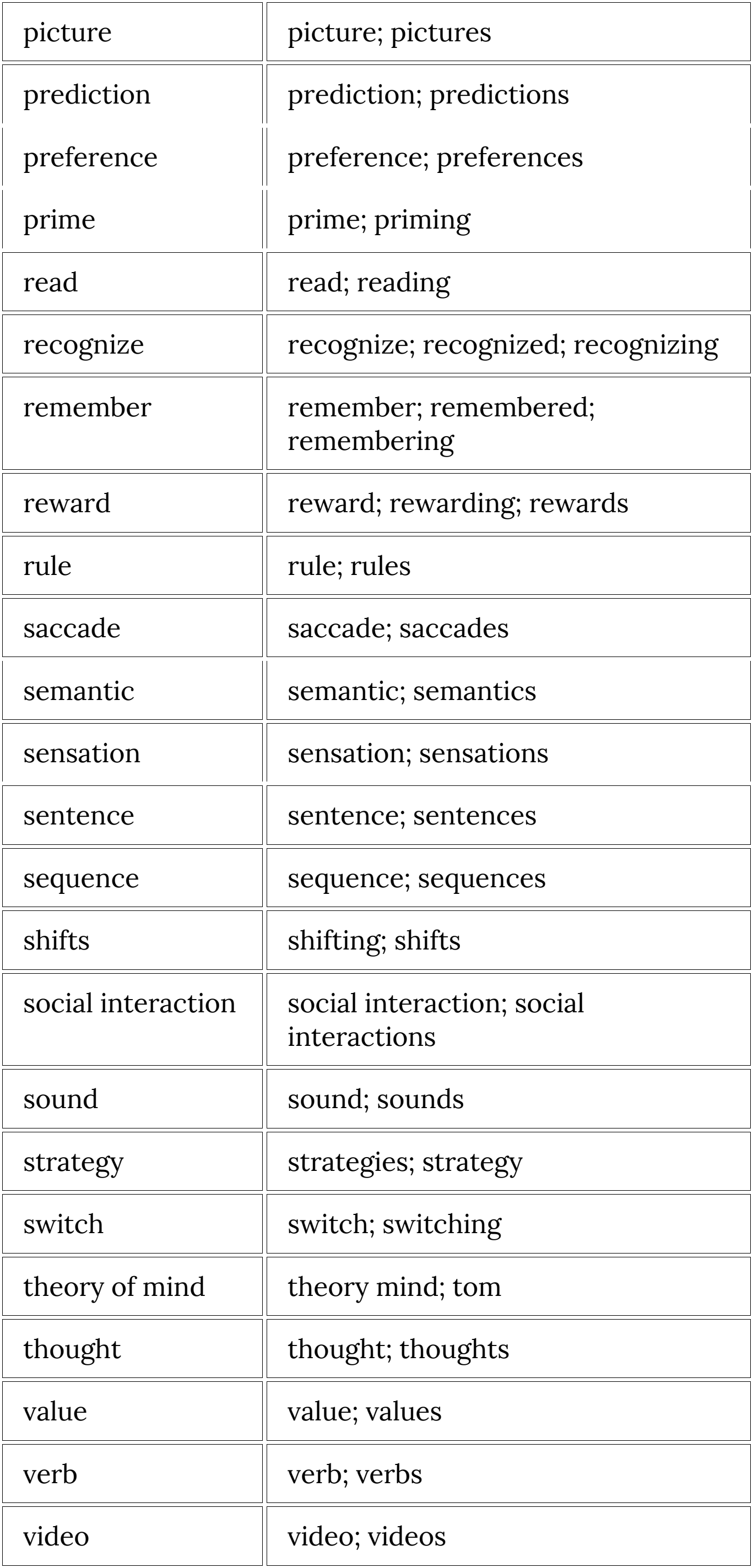
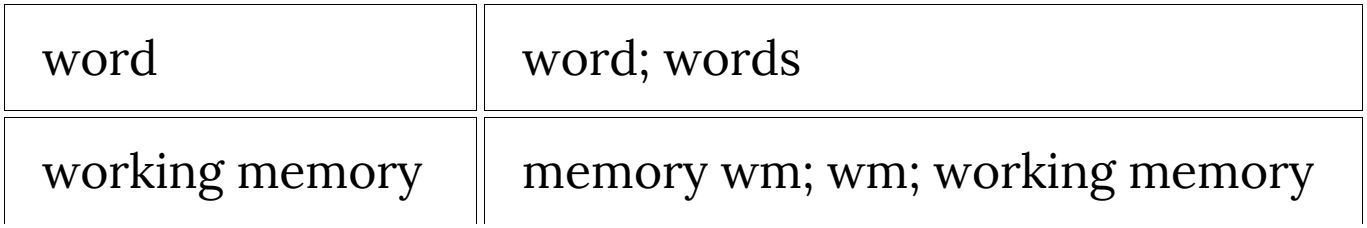

**Supplementary Figure S2.**
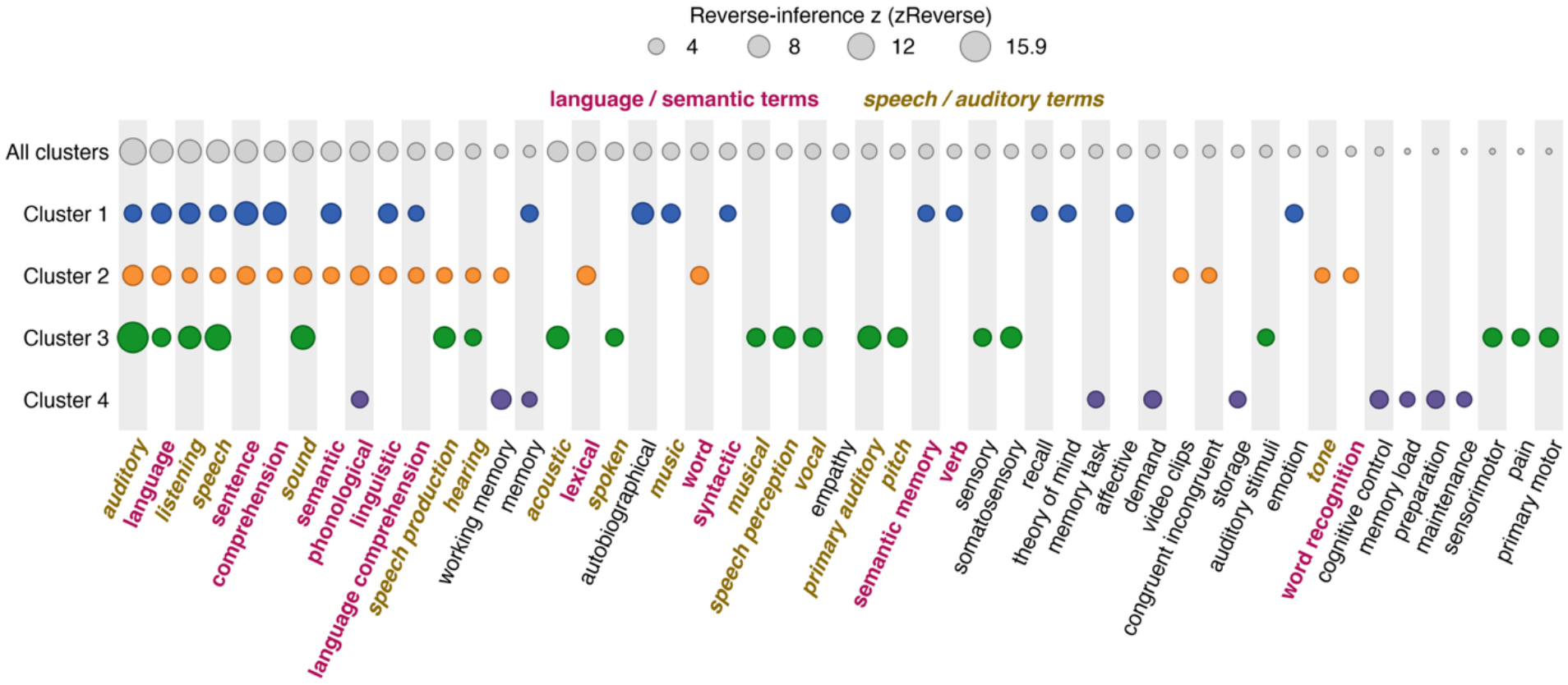
Functional decoding with morphological variants merged. Same analysis as Fig. 5, after merging all morphological variants of the same word (singular/plural and -ed/-ing forms) and the abbreviations of theory of mind (*tom*, *theory mind*) and working memory (*wm*, *memory wm*) into one term, whose zReverse is the highest of its variants (groups listed in Table S5); *names/naming* and *verb/verbal* were kept separate because their meanings differ. For each cluster, the 20 highest-ranked terms surviving Benjamini–Hochberg correction (q < 0.05) are shown (20 for C1–C3; 10 for C4). The pattern is unchanged: 51 terms, four terms (*auditory, language, listening, and speech*) shared by C1–C3, none shared by all four, and C4 uncorrelated with the other loci (Spearman ρ = −0.04 to 0.07, against 0.27 to 0.33 among C1–C3). Colours and term categories as in Fig. 5.

## References

Amunts, K., & Zilles, K. (2015). Architectonic mapping of the human brain beyond Brodmann. Neuron, 88(6), 1086–1107. 10.1016/j.neuron.2015.12.001

Baldo, J. V., Arévalo, A., Patterson, J. P., & Dronkers, N. F. (2013). Grey and white matter correlates of picture naming: Evidence from a voxel-based lesion analysis of the Boston Naming Test. Cortex, 49(3), 658–667. 10.1016/j.cortex.2012.03.001

Benjamini, Y., & Hochberg, Y. (1995). Controlling the false discovery rate: A practical and powerful approach to multiple testing. Journal of the Royal Statistical Society: Series B (Methodological), 57(1), 289–300. 10.1111/j.2517-6161.1995.tb02031.x

Bowren, M., Bruss, J., Manzel, K., Edwards, D., Liu, C., Corbetta, M., Tranel, D., & Boes, A. D. (2022). Post-stroke outcomes predicted from multivariate lesion-behaviour and lesion network mapping. Brain, 145(4), 1338–1353. 10.1093/brain/awac010

Carrera, E., & Tononi, G. (2014). Diaschisis: Past, present, future. Brain, 137(9), 2408–2422. 10.1093/brain/awu101

Catani, M., Dell’Acqua, F., Bizzi, A., Forkel, S. J., Williams, S. C., Simmons, A., Murphy, D. G., & Thiebaut de Schotten, M. (2012). Beyond cortical localization in clinico-anatomical correlation. Cortex, 48(10), 1262–1287. 10.1016/j.cortex.2012.07.001

Catani, M., Jones, D. K., & ffytche, D. H. (2005). Perisylvian language networks of the human brain. Annals of Neurology, 57(1), 8–16. 10.1002/ana.20319

Catani, M., & Mesulam, M. (2008). The arcuate fasciculus and the disconnection theme in language and aphasia: History and current state. Cortex, 44(8), 953–961. 10.1016/j.cortex.2008.04.002

Catani, M., & Thiebaut de Schotten, M. (2008). A diffusion tensor imaging tractography atlas for virtual in vivo dissections. Cortex, 44(8), 1105–1132. 10.1016/j.cortex.2008.05.004

Corbetta, M., Siegel, J. S., & Shulman, G. L. (2018). On the low dimensionality of behavioral deficits and alterations of brain network connectivity after focal injury. Cortex, 107, 229–237. 10.1016/j.cortex.2017.12.017

Dell, G. S., Schwartz, M. F., Nozari, N., Faseyitan, O., & Coslett, H. B. (2013). Voxel-based lesion-parameter mapping: Identifying the neural correlates of a computational model of word production. Cognition, 128(3), 380–396. 10.1016/j.cognition.2013.05.007

Dick, A. S., Bernal, B., & Tremblay, P. (2014). The language connectome: New pathways, new concepts. The Neuroscientist, 20(5), 453–467. 10.1177/1073858413513502

Dick, A. S., Garic, D., Graziano, P., & Tremblay, P. (2019). The frontal aslant tract (FAT) and its role in speech, language and executive function. Cortex, 111, 148–163. 10.1016/j.cortex.2018.10.015

Duncan, J., & Owen, A. M. (2000). Common regions of the human frontal lobe recruited by diverse cognitive demands. Trends in Neurosciences, 23(10), 475–483. 10.1016/S0166-2236(00)01633-7

Embick, D., & Poeppel, D. (2015). Towards a computational(ist) neurobiology of language: Correlational, integrated and explanatory neurolinguistics. Language, Cognition and Neuroscience, 30(4), 357–366. 10.1080/23273798.2014.980750

Faroqi-Shah, Y., Kling, T., Solomon, J., Liu, S., Park, G., & Braun, A. (2014). Lesion analysis of language production deficits in aphasia. Aphasiology, 28(3), 258–277. 10.1080/02687038.2013.853023

Fedorenko, E., Ivanova, A. A., & Regev, T. I. (2024). The language network as a natural kind within the broader landscape of the human brain. Nature Reviews Neuroscience, 25(5), 289–312. 10.1038/s41583-024-00802-4

Fitz, H., Hagoort, P., & Petersson, K. M. (2024). Neurobiological causal models of language processing. Neurobiology of Language, 5(1), 225–247. 10.1162/nol_a_00133

Forkel, S. J., & Catani, M. (2018). Lesion mapping in acute stroke aphasia and its implications for recovery. Neuropsychologia, 115, 88–100. 10.1016/j.neuropsychologia.2018.03.036

Forkel, S. J., Dulyan, L., Schilling, K., & Thiebaut de Schotten, M. (2026). Neurovariability as a signature of adaptive brain function. Brain Structure and Function, 231(6), Article 83. 10.1007/s00429-026-03138-0

Forkel, S. J., Friedrich, P., Thiebaut de Schotten, M., & Howells, H. (2022b). White matter variability, cognition, and disorders: A systematic review. Brain Structure and Function, 227(2), 529–544. 10.1007/s00429-021-02382-w

Forkel, S. J., & Hagoort, P. (2024). Redefining language networks: Connectivity beyond localised regions. Brain Structure and Function, 229(9), 2073–2078. 10.1007/s00429-024-02859-4

Forkel, S. J., Labache, L., Nachev, P., Thiebaut de Schotten, M., & Hesling, I. (2022a). Stroke disconnectome decodes reading networks. Brain Structure and Function, 227(9), 2897–2908. 10.1007/s00429-022-02575-x

Foulon, C., Cerliani, L., Kinkingnéhun, S., Levy, R., Rosso, C., Urbanski, M., Volle, E., & Thiebaut de Schotten, M. (2018). Advanced lesion symptom mapping analyses and implementation as BCBtoolkit. GigaScience, 7(3), giy004. 10.1093/gigascience/giy004

Friederici, A. D. (2012). The cortical language circuit: From auditory perception to sentence comprehension. Trends in Cognitive Sciences, 16(5), 262–268. 10.1016/j.tics.2012.04.001

Friederici, A. D. (2015). White-matter pathways for speech and language processing. In G. G. Celesia & G. Hickok (Eds.), Handbook of clinical neurology (Vol. 129, pp. 177–186). Elsevier. 10.1016/B978-0-444-62630-1.00010-X

Friederici, A. D. (2016). The neuroanatomical pathway model of language: Syntactic and semantic networks. In G. Hickok & S. L. Small (Eds.), Neurobiology of language (pp. 349–356). Academic Press. 10.1016/B978-0-12-407794-2.00029-8

Friston, K. J., & Price, C. J. (2011). Modules and brain mapping. Cognitive Neuropsychology, 28(3–4), 241–250. 10.1080/02643294.2011.558835

Gajardo-Vidal, A., Lorca-Puls, D. L., Crinion, J. T., White, J., Seghier, M. L., Leff, A. P., Hope, T. M. H., Ludersdorfer, P., Green, D. W., Bowman, H., & Price, C. J. (2018). How distributed processing produces false negatives in voxel-based lesion-deficit analyses. Neuropsychologia, 115, 124–133. 10.1016/j.neuropsychologia.2018.02.025

Glasser, M. F., Coalson, T. S., Robinson, E. C., Hacker, C. D., Harwell, J., Yacoub, E., Ugurbil, K., Andersson, J., Beckmann, C. F., Jenkinson, M., Smith, S. M., & Van Essen, D. C. (2016). A multi-modal parcellation of human cerebral cortex. Nature, 536(7615), 171–178. 10.1038/nature18933

Griffis, J. C., Nenert, R., Allendorfer, J. B., & Szaflarski, J. P. (2017). Damage to white matter bottlenecks contributes to language impairments after left hemispheric stroke. NeuroImage: Clinical, 14, 552–565. 10.1016/j.nicl.2017.02.019

Hagoort, P. (2013). MUC (Memory, Unification, Control) and beyond. Frontiers in Psychology, 4, Article 416. 10.3389/fpsyg.2013.00416

Hagoort, P., & Indefrey, P. (2014). The neurobiology of language beyond single words. Annual Review of Neuroscience, 37, 347–362. 10.1146/annurev-neuro-071013-013847

Harvey, D. Y., & Schnur, T. T. (2015). Distinct loci of lexical and semantic access deficits in aphasia: Evidence from voxel-based lesion-symptom mapping and diffusion tensor imaging. Cortex, 67, 37–58. 10.1016/j.cortex.2015.03.004

Hayden, B. Y., Heilbronner, S. R., & Yoo, S. B. M. (2026). Rethinking the centrality of brain areas in understanding functional organization. Nature Neuroscience, 29(2), 267–278. 10.1038/s41593-025-02166-z

Hickok, G. (2012). Computational neuroanatomy of speech production. Nature Reviews Neuroscience, 13(2), 135–145. 10.1038/nrn3158

Hickok, G., & Poeppel, D. (2007). The cortical organization of speech processing. Nature Reviews Neuroscience, 8(5), 393–402. 10.1038/nrn2113

Indefrey, P. (2011). The spatial and temporal signatures of word production components: A critical update. Frontiers in Psychology, 2, Article 255. 10.3389/fpsyg.2011.00255

Indefrey, P., & Levelt, W. J. M. (2004). The spatial and temporal signatures of word production components. Cognition, 92(1–2), 101–144. 10.1016/j.cognition.2002.06.001

Ivanova, M. V., Isaev, D. Y., Dragoy, O. V., Akinina, Y. S., Petrushevskiy, A. G., Fedina, O. N., Shklovsky, V. M., & Dronkers, N. F. (2016). Diffusion-tensor imaging of major white matter tracts and their role in language processing in aphasia. Cortex, 85, 165–181. 10.1016/j.cortex.2016.04.019

Ivanova, M. V., Zhong, A., Turken, A., Baldo, J. V., & Dronkers, N. F. (2021). Functional contributions of the arcuate fasciculus to language processing. Frontiers in Human Neuroscience, 15, Article 672665. 10.3389/fnhum.2021.672665

Jackson, R. L. (2021). The neural correlates of semantic control revisited. NeuroImage, 224, Article 117444. 10.1016/j.neuroimage.2020.117444

Lambon Ralph, M. A., Jefferies, E., Patterson, K., & Rogers, T. T. (2017). The neural and computational bases of semantic cognition. Nature Reviews Neuroscience, 18(1), 42–55. 10.1038/nrn.2016.150

Lancaster, J. L., Woldorff, M. G., Parsons, L. M., Liotti, M., Freitas, C. S., Rainey, L., Kochunov, P. V., Nickerson, D., Mikiten, S. A., & Fox, P. T. (2000). Automated Talairach atlas labels for functional brain mapping. Human Brain Mapping, 10(3), 120–131. 10.1002/1097-0193(200007)10:3<120::AID-HBM30>3.0.CO;2-8

Levelt, W. J. M., Roelofs, A., & Meyer, A. S. (1999). A theory of lexical access in speech production. Behavioral and Brain Sciences, 22(1), 1–38. 10.1017/S0140525X99001776

Margulies, D. S., Ghosh, S. S., Goulas, A., Falkiewicz, M., Huntenburg, J. M., Langs, G., Bezgin, G., Eickhoff, S. B., Castellanos, F. X., Petrides, M., Jefferies, E., & Smallwood, J. (2016). Situating the default-mode network along a principal gradient of macroscale cortical organization. Proceedings of the National Academy of Sciences, 113(44), 12574–12579. 10.1073/pnas.1608282113

Matchin, W., Basilakos, A., den Ouden, D.-B., Stark, B. C., Hickok, G., & Fridriksson, J. (2022). Functional differentiation in the language network revealed by lesion-symptom mapping. NeuroImage, 247, Article 118778. 10.1016/j.neuroimage.2021.118778

McInnes, L., Healy, J., & Melville, J. (2018). *UMAP: Uniform manifold approximation and projection for dimension reduction* [Preprint]. arXiv. 10.48550/arXiv.1802.03426

Mesulam, M.-M. (1990). Large-scale neurocognitive networks and distributed processing for attention, language, and memory. Annals of Neurology, 28(5), 597–613. 10.1002/ana.410280502

Mirman, D., Chen, Q., Zhang, Y., Wang, Z., Faseyitan, O. K., Coslett, H. B., & Schwartz, M. F. (2015). Neural organization of spoken language revealed by lesion–symptom mapping. Nature Communications, 6, Article 6762. 10.1038/ncomms7762

von Monakow, C. (1914). Die Lokalisation im Grosshirn und der Abbau der Funktion durch kortikale Herde. J. F. Bergmann.

Nozais, V., Forkel, S. J., Foulon, C., Petit, L., & Thiebaut de Schotten, M. (2021). Functionnectome as a framework to analyse the contribution of brain circuits to fMRI. Communications Biology, 4, Article 1035. 10.1038/s42003-021-02530-2

Nozais, V., Forkel, S. J., Petit, L., Talozzi, L., Corbetta, M., Thiebaut de Schotten, M., & Joliot, M. (2023). Atlasing white matter and grey matter joint contributions to resting-state networks in the human brain. Communications Biology, 6, Article 726. 10.1038/s42003-023-05107-3

Pacella, V., Nozais, V., Talozzi, L., Abdallah, M., Wassermann, D., Forkel, S. J., & Thiebaut de Schotten, M. (2024). The morphospace of the brain-cognition organisation. Nature Communications, 15, Article 8452. 10.1038/s41467-024-52186-9

Palomero-Gallagher, N., & Zilles, K. (2018). Cyto- and receptor architectonic mapping of the human brain. In G. Vallar & H. B. Coslett (Eds.), Handbook of clinical neurology (Vol. 150, pp. 355–387). Elsevier. 10.1016/B978-0-444-63639-3.00024-4

Piai, V., & Eikelboom, D. (2023). Brain areas critical for picture naming: A systematic review and meta-analysis of lesion-symptom mapping studies. Neurobiology of Language, 4(2), 280–296. 10.1162/nol_a_00097

Poeppel, D. (2012). The maps problem and the mapping problem: Two challenges for a cognitive neuroscience of speech and language. Cognitive Neuropsychology, 29(1–2), 34–55. 10.1080/02643294.2012.710600

Poldrack, R. A. (2011). Inferring mental states from neuroimaging data: From reverse inference to large-scale decoding. Neuron, 72(5), 692–697. 10.1016/j.neuron.2011.11.001

Price, C. J. (2012). A review and synthesis of the first 20 years of PET and fMRI studies of heard speech, spoken language and reading. NeuroImage, 62(2), 816–847. 10.1016/j.neuroimage.2012.04.062

Price, C. J., & Friston, K. J. (2002). Degeneracy and cognitive anatomy. Trends in Cognitive Sciences, 6(10), 416–421. 10.1016/S1364-6613(02)01976-9

Rojkova, K., Volle, E., Urbanski, M., Humbert, F., Dell’Acqua, F., & Thiebaut de Schotten, M. (2016). Atlasing the frontal lobe connections and their variability due to age and education: A spherical deconvolution tractography study. Brain Structure and Function, 221(3), 1751–1766. 10.1007/s00429-015-1001-3

Rolls, E. T., Huang, C.-C., Lin, C.-P., Feng, J., & Joliot, M. (2020). Automated anatomical labelling atlas 3. NeuroImage, 206, Article 116189. 10.1016/j.neuroimage.2019.116189

Salo, T., Yarkoni, T., Nichols, T. E., Poline, J.-B., Bilgel, M., Bottenhorn, K. L., Eickhoff, S. B., Jarecka, D., Kent, J. D., Kimbler, A., Nielson, D. M., Oudyk, K. M., Peraza, J. A., Pérez, A., Reeders, P. C., Yanes, J. A., & Laird, A. R. (2023). NiMARE: Neuroimaging Meta-Analysis Research Environment. Aperture Neuro, 3, 1–32. 10.52294/001c.87681

Salvalaggio, A., De Filippo De Grazia, M., Zorzi, M., Thiebaut de Schotten, M., & Corbetta, M. (2020). Post-stroke deficit prediction from lesion and indirect structural and functional disconnection. Brain, 143(7), 2173–2188. 10.1093/brain/awaa156

Saur, D., Kreher, B. W., Schnell, S., Kümmerer, D., Kellmeyer, P., Vry, M.-S., Umarova, R., Musso, M., Glauche, V., Abel, S., Huber, W., Rijntjes, M., Hennig, J., & Weiller, C. (2008). Ventral and dorsal pathways for language. Proceedings of the National Academy of Sciences, 105(46), 18035–18040. 10.1073/pnas.0805234105

Schaefer, A., Kong, R., Gordon, E. M., Laumann, T. O., Zuo, X.-N., Holmes, A. J., Eickhoff, S. B., & Yeo, B. T. T. (2018). Local-global parcellation of the human cerebral cortex from intrinsic functional connectivity MRI. Cerebral Cortex, 28(9), 3095–3114. 10.1093/cercor/bhx179

Schwartz, M. F., Faseyitan, O., Kim, J., & Coslett, H. B. (2012). The dorsal stream contribution to phonological retrieval in object naming. Brain, 135(12), 3799–3814. 10.1093/brain/aws300

Talairach, J., & Tournoux, P. (1988). Co-planar stereotaxic atlas of the human brain. Thieme.

Thiebaut de Schotten, M., & Forkel, S. J. (2022). The emergent properties of the connected brain. Science, 378(6619), 505–510. 10.1126/science.abq2591

Thiebaut de Schotten, M., Foulon, C., & Nachev, P. (2020). Brain disconnections link structural connectivity with function and behaviour. Nature Communications, 11, Article 5094. 10.1038/s41467-020-18920-9

Thompson-Schill, S. L., D’Esposito, M., Aguirre, G. K., & Farah, M. J. (1997). Role of left inferior prefrontal cortex in retrieval of semantic knowledge: A reevaluation. Proceedings of the National Academy of Sciences, 94(26), 14792–14797. 10.1073/pnas.94.26.14792

Turken, A. U., & Dronkers, N. F. (2011). The neural architecture of the language comprehension network: Converging evidence from lesion and connectivity analyses. Frontiers in Systems Neuroscience, 5, Article 1. 10.3389/fnsys.2011.00001

Yarkoni, T., Poldrack, R. A., Nichols, T. E., Van Essen, D. C., & Wager, T. D. (2011). Large-scale automated synthesis of human functional neuroimaging data. Nature Methods, 8(8), 665–670. 10.1038/nmeth.1635

Yu, L., Dugan, P., Doyle, W., Devinsky, O., Friedman, D., & Flinker, A. (2025). A left-lateralized dorsolateral prefrontal network for naming. Cell Reports, 44(5), Article 115677. 10.1016/j.celrep.2025.115677

Zilles, K., & Palomero-Gallagher, N. (2017). Multiple transmitter receptors in regions and layers of the human cerebral cortex. Frontiers in Neuroanatomy, 11, Article 78. 10.3389/fnana.2017.00078

