## Supplementary Materials for "From lesion location to distributed brain organisation in picture-naming deficits"

*Abbreviated title:* **Picture-naming deficits across levels of brain organisation**


Irene Bellin [1,2,&]*, Alice Naomi Preti [1]*, Lilit Dulyan [1,2], Stephanie J. Forkel [1-3,&]

[1] *Donders Institute for Brain, Cognition and Behaviour, Radboud University, Nijmegen, The Netherlands*

[2] *Max Planck Institute for Psycholinguistics, Nijmegen, The Netherlands*

[3] *Department of Psychology, School of Human and Community Development, University of the Witwatersrand, Johannesburg, South Africa*

**ORCIDS**: IB: 0009-0009-1543-7794, ANP: 0000-0002-3648-9173, LD: 0000-0002-8652-7828, SJF 0000-0003-0493-0283



**Keywords**: picture naming; aphasia; lesion–symptom mapping; structural disconnection; white matter; language network



& Corresponding authors: Stephanie.forkel@gmail.com irene.bellin@donders.ru.nl

**Authors contributed equally*

### Supplementary Materials

**Table S1.** Lesion-associated loci from the picture-naming ALE meta-analysis

| Cluster | Cluster description | ALE peak (MNI) | Centre of gravity (MNI) | Voxel count | Volume ($mm^3$) |
| --- | --- | --- | --- | --- | --- |
| C1 | Anterior temporal L | −42, −2, −24 | −46.3, −3.9, −18.5 | 842 | 6,736 |
| C2 | Posterior temporal–inferior parietal L | −42, −48, 32 | −42.2, −43.6, 20.3 | 776 | 6,208 |
| C3 | Postcentral–perisylvian L | −62, −10, 14 | −60.8, −11.6, 11.8 | 477 | 3,816 |
| C4 | Middle frontal L | −30, 40, 20 | −34.5, 38.6, 20.7 | 295 | 2,360 |

***Table note:*** *ALE peak coordinates correspond to the maximum ALE statistic within each significant cluster. Centres of gravity were calculated from the complete binary cluster masks used for subsequent functional and connectional analyses. Coordinates are reported in MNI space. Voxel counts and volumes refer to the thresholded cluster masks.*

**Table S2. Tractotron proportion of tract damage (%)**

| Tract | Hemisphere | C1 | C2 | C3 | C4 |
| --- | --- | --- | --- | --- | --- |
| Anterior thalamic projections | Left | 69.7 | 70.9 | 43.1 | 68.0 |
| Arcuate fasciculus, anterior segment | Left | 92.3 | 99.1 | 99.1 | 68.8 |
| Arcuate fasciculus, long segment | Left | 99.6 | 100.0 | 99.6 | 96.6 |
| Arcuate fasciculus, posterior segment | Left | 97.1 | 99.4 | 97.8 | 96.4 |
| Cingulum | Left | 56.6 | 61.8 | 33.0 | 69.7 |
| Cingulum (anterior) | Left | 54.3 | 58.8 | 36.0 | 74.3 |
| Cingulum (posterior) | Left | 63.3 | 65.8 | 23.8 | 65.9 |
| Corticospinal | Left | 40.6 | 37.6 | 20.9 | 33.3 |
| Face U-tract | Left | 92.8 | 99.6 | 99.6 | 30.2 |
| Frontal aslant tract | Left | 80.8 | 88.7 | 56.5 | 85.4 |
| Frontal inferior longitudinal | Left | 98.2 | 99.5 | 91.2 | 97.0 |
| Frontal orbito-polar | Left | 97.4 | 98.8 | 57.1 | 77.2 |
| Frontal superior longitudinal | Left | 65.2 | 86.2 | 38.6 | 79.1 |

| | | | | | |
|---|---|---:|---:|---:|---:|
| Fronto-insular tract 1 | Left | 0.0 | 0.0 | 0.0 | 0.0 |
| Fronto-insular tract 2 | Left | 0.0 | 0.0 | 0.0 | 0.0 |
| Fronto-insular tract 3 | Left | 100.0 | 100.0 | 99.0 | 67.9 |
| Fronto-insular tract 4 | Left | 97.9 | 99.9 | 99.7 | 60.5 |
| Fronto-insular tract 5 | Left | 97.7 | 100.0 | 99.9 | 66.0 |
| Fronto-marginal tract | Left | 94.8 | 99.2 | 63.4 | 98.0 |
| Fronto-striatal | Left | 75.8 | 76.9 | 47.0 | 69.2 |
| Hand inferior U-tract | Left | 83.7 | 98.1 | 98.1 | 61.6 |
| Hand middle U-tract | Left | 0.0 | 0.0 | 0.0 | 0.0 |
| Hand superior U-tract | Left | 78.1 | 89.2 | 68.1 | 68.6 |
| Inferior fronto-occipital fasciculus | Left | 98.1 | 99.1 | 81.0 | 95.0 |
| Inferior longitudinal | Left | 98.2 | 97.3 | 71.5 | 94.7 |
| Optic radiations | Left | 90.8 | 90.7 | 74.3 | 87.1 |
| Paracentral U-tract | Left | 25.9 | 29.1 | 3.5 | 25.5 |
| Pons | Left | 57.4 | 59.8 | 32.4 | 53.5 |
| Superior longitudinal fasciculus I | Left | 69.9 | 77.9 | 50.5 | 79.6 |
| Superior longitudinal fasciculus II | Left | 94.5 | 99.4 | 90.9 | 93.8 |
| Superior longitudinal fasciculus III | Left | 96.8 | 99.5 | 98.6 | 86.5 |
| Uncinate | Left | 97.2 | 98.0 | 74.0 | 88.0 |
| Anterior commissure | – | 37.7 | 28.0 | 18.2 | 27.4 |
| Corpus callosum | – | 38.8 | 41.8 | 30.3 | 39.5 |
| Fornix | – | 36.4 | 36.3 | 25.1 | 33.8 |
| Frontal commissural | – | 34.7 | 37.8 | 19.6 | 35.6 |
| Anterior thalamic projections | Right | 0.0 | 0.1 | 0.0 | 0.1 |
| Arcuate fasciculus, anterior segment | Right | 0.0 | 0.0 | 0.0 | 0.0 |
| Arcuate fasciculus, long segment | Right | 0.0 | 0.0 | 0.0 | 0.0 |
| Arcuate fasciculus, posterior segment | Right | 0.0 | 0.0 | 0.0 | 0.0 |
| Cingulum | Right | 0.1 | 0.3 | 0.0 | 0.4 |
| Cingulum (anterior) | Right | 0.3 | 0.6 | 0.0 | 0.5 |
| Cingulum (posterior) | Right | 0.0 | 0.1 | 0.0 | 0.2 |
| Corticospinal | Right | 0.0 | 0.0 | 0.0 | 0.0 |
| Face U-tract | Right | 0.0 | 0.0 | 0.0 | 0.0 |
| Frontal aslant tract | Right | 0.0 | 0.0 | 0.0 | 0.0 |
| Frontal inferior longitudinal | Right | 0.0 | 0.0 | 0.0 | 0.0 |
| Frontal orbito-polar | Right | 0.0 | 0.0 | 0.0 | 0.0 |
| Frontal superior longitudinal | Right | 0.0 | 0.0 | 0.0 | 0.0 |
| Fronto-insular tract 1 | Right | 0.0 | 0.0 | 0.0 | 0.0 |
| Fronto-insular tract 2 | Right | 0.0 | 0.0 | 0.0 | 0.0 |
| Fronto-insular tract 3 | Right | 0.0 | 0.0 | 0.0 | 0.0 |
| Fronto-insular tract 4 | Right | 0.0 | 0.0 | 0.0 | 0.0 |

| | | | | | |
|---|---|---:|---:|---:|---:|
| Fronto-insular tract 5 | Right | 0.0 | 0.0 | 0.0 | 0.0 |
| Fronto-marginal tract | Right | 0.0 | 0.0 | 0.0 | 0.0 |
| Fronto-striatal | Right | 0.0 | 0.1 | 0.0 | 0.0 |
| Hand inferior U-tract | Right | 0.0 | 0.0 | 0.0 | 0.0 |
| Hand middle U-tract | Right | 0.0 | 0.0 | 0.0 | 0.0 |
| Hand superior U-tract | Right | 0.0 | 0.0 | 0.0 | 0.0 |
| Inferior fronto-occipital fasciculus | Right | 0.2 | 0.2 | 0.0 | 0.1 |
| Inferior longitudinal | Right | 0.1 | 0.1 | 0.0 | 0.0 |
| Optic radiations | Right | 0.0 | 0.0 | 0.0 | 0.0 |
| Paracentral U-tract | Right | 0.0 | 0.0 | 0.0 | 0.0 |
| Pons | Right | 0.0 | 0.0 | 0.0 | 0.0 |
| Superior longitudinal fasciculus I | Right | 0.1 | 0.2 | 0.0 | 0.1 |
| Superior longitudinal fasciculus II | Right | 0.0 | 0.0 | 0.0 | 0.0 |
| Superior longitudinal fasciculus III | Right | 0.0 | 0.0 | 0.0 | 0.0 |
| Uncinate | Right | 0.1 | 0.1 | 0.0 | 0.0 |

Note. Proportion: volume of the tract intersected by the locus divided by the total tract volume, expressed as a percentage. Values were obtained with Tractotron (BCBtoolkit; Foulon et al., 2018) and the probabilistic white matter atlas of Rojkova et al. (2016), for each lesion-associated locus: C1, anterior temporal; C2, posterior temporal–inferior parietal; C3, postcentral–perisylvian; C4, middle frontal. Left-hemisphere and unpaired tracts ($n = 36$) entered the profile-similarity analysis in Fig. 2b; right-hemisphere tracts are listed for completeness.

**Table S3. Tractotron probability of tract damage**

| Tract | Hemisphere | C1 | C2 | C3 | C4 |
|---|---|---:|---:|---:|---:|
| Anterior thalamic projections | Left | 0.78 | 1.00 | 0.72 | 0.97 |
| Arcuate fasciculus, anterior segment | Left | 0.61 | 0.99 | 0.94 | 0.55 |
| Arcuate fasciculus, long segment | Left | 0.95 | 1.00 | 0.80 | 0.91 |
| Arcuate fasciculus, posterior segment | Left | 0.92 | 1.00 | 0.99 | 0.86 |
| Cingulum | Left | 0.48 | 0.81 | 0.37 | 0.90 |
| Cingulum (anterior) | Left | 0.38 | 0.82 | 0.37 | 0.86 |
| Cingulum (posterior) | Left | 0.32 | 0.39 | 0.09 | 0.23 |
| Corticospinal | Left | 0.90 | 1.00 | 0.75 | 0.99 |
| Face U-tract | Left | 0.07 | 0.44 | 0.73 | 0.02 |
| Frontal aslant tract | Left | 0.99 | 1.00 | 0.92 | 0.99 |
| Frontal inferior longitudinal | Left | 0.72 | 0.87 | 0.60 | 0.71 |
| Frontal orbito-polar | Left | 0.76 | 0.87 | 0.20 | 0.53 |
| Frontal superior longitudinal | Left | 0.41 | 0.73 | 0.11 | 0.87 |
| Fronto-insular tract 1 | Left | 0.11 | 0.14 | 0.03 | 0.10 |
| Fronto-insular tract 2 | Left | 0.21 | 0.32 | 0.17 | 0.30 |
| Fronto-insular tract 3 | Left | 0.49 | 0.68 | 0.46 | 0.34 |
| Fronto-insular tract 4 | Left | 0.88 | 0.98 | 0.93 | 0.71 |
| Fronto-insular tract 5 | Left | 0.83 | 0.93 | 0.87 | 0.61 |

| | | | | | |
|---|---|---|---|---|---|
| Fronto-marginal tract | Left | 0.29 | 0.71 | 0.25 | 0.68 |
| Fronto-striatal | Left | 0.91 | 1.00 | 0.73 | 1.00 |
| Hand inferior U-tract | Left | 0.65 | 0.90 | 0.78 | 0.72 |
| Hand middle U-tract | Left | 0.06 | 0.20 | 0.11 | 0.18 |
| Hand superior U-tract | Left | 0.11 | 0.48 | 0.16 | 0.41 |
| Inferior fronto-occipital fasciculus | Left | 1.00 | 1.00 | 0.99 | 0.98 |
| Inferior longitudinal | Left | 1.00 | 1.00 | 0.63 | 0.96 |
| Optic radiations | Left | 1.00 | 1.00 | 0.49 | 0.93 |
| Paracentral U-tract | Left | 0.01 | 0.03 | 0.01 | 0.01 |
| Pons | Left | 0.77 | 0.98 | 0.70 | 0.99 |
| Superior longitudinal fasciculus I | Left | 0.59 | 0.86 | 0.38 | 0.86 |
| Superior longitudinal fasciculus II | Left | 0.95 | 1.00 | 0.78 | 0.98 |
| Superior longitudinal fasciculus III | Left | 0.98 | 1.00 | 0.98 | 0.94 |
| Uncinate | Left | 0.98 | 0.98 | 0.48 | 0.90 |
| Anterior commissure | – | 0.82 | 0.89 | 0.22 | 0.66 |
| Corpus callosum | – | 1.00 | 1.00 | 0.90 | 1.00 |
| Fornix | – | 0.86 | 0.87 | 0.25 | 0.74 |
| Frontal commissural | – | 0.70 | 0.92 | 0.49 | 1.00 |
| Anterior thalamic projections | Right | 0.01 | 0.01 | 0.00 | 0.01 |
| Arcuate fasciculus, anterior segment | Right | 0.00 | 0.00 | 0.00 | 0.00 |
| Arcuate fasciculus, long segment | Right | 0.00 | 0.00 | 0.00 | 0.00 |
| Arcuate fasciculus, posterior segment | Right | 0.00 | 0.00 | 0.00 | 0.00 |
| Cingulum | Right | 0.01 | 0.01 | 0.00 | 0.01 |
| Cingulum (anterior) | Right | 0.01 | 0.01 | 0.01 | 0.02 |
| Cingulum (posterior) | Right | 0.00 | 0.01 | 0.00 | 0.01 |
| Corticospinal | Right | 0.00 | 0.00 | 0.00 | 0.00 |
| Face U-tract | Right | 0.00 | 0.00 | 0.00 | 0.00 |
| Frontal aslant tract | Right | 0.01 | 0.01 | 0.00 | 0.00 |
| Frontal inferior longitudinal | Right | 0.00 | 0.00 | 0.00 | 0.00 |
| Frontal orbito-polar | Right | 0.00 | 0.00 | 0.00 | 0.00 |
| Frontal superior longitudinal | Right | 0.00 | 0.00 | 0.00 | 0.00 |
| Fronto-insular tract 1 | Right | 0.00 | 0.00 | 0.00 | 0.00 |
| Fronto-insular tract 2 | Right | 0.00 | 0.00 | 0.00 | 0.00 |
| Fronto-insular tract 3 | Right | 0.00 | 0.00 | 0.00 | 0.00 |
| Fronto-insular tract 4 | Right | 0.00 | 0.00 | 0.00 | 0.00 |
| Fronto-insular tract 5 | Right | 0.00 | 0.00 | 0.00 | 0.00 |
| Fronto-marginal tract | Right | 0.00 | 0.00 | 0.00 | 0.00 |
| Fronto-striatal | Right | 0.01 | 0.01 | 0.00 | 0.01 |
| Hand inferior U-tract | Right | 0.00 | 0.00 | 0.00 | 0.00 |
| Hand middle U-tract | Right | 0.00 | 0.00 | 0.00 | 0.00 |

| | | | | | |
|---|---|---:|---:|---:|---:|
| Hand superior U-tract | Right | 0.00 | 0.00 | 0.00 | 0.00 |
| Inferior fronto-occipital fasciculus | Right | 0.05 | 0.03 | 0.01 | 0.01 |
| Inferior longitudinal | Right | 0.03 | 0.02 | 0.00 | 0.01 |
| Optic radiations | Right | 0.01 | 0.01 | 0.00 | 0.00 |
| Paracentral U-tract | Right | 0.00 | 0.00 | 0.00 | 0.00 |
| Pons | Right | 0.00 | 0.00 | 0.00 | 0.00 |
| Superior longitudinal fasciculus I | Right | 0.01 | 0.01 | 0.01 | 0.01 |
| Superior longitudinal fasciculus II | Right | 0.00 | 0.00 | 0.00 | 0.00 |
| Superior longitudinal fasciculus III | Right | 0.00 | 0.00 | 0.00 | 0.00 |
| Uncinate | Right | 0.01 | 0.01 | 0.00 | 0.00 |

Note. Probability: maximum tract-atlas value intersected by the locus (0–1). Values were obtained with Tractotron (BCBtoolkit; Foulon et al., 2018) and the probabilistic white matter atlas of Rojkova et al. (2016), for each lesion-associated locus: C1, anterior temporal; C2, posterior temporal–inferior parietal; C3, postcentral–perisylvian; C4, middle frontal. Left-hemisphere and unpaired tracts (n = 36) entered the profile-similarity analysis in Fig. 2b; right-hemisphere tracts are listed for completeness.

**Table S4. Sensitivity of spatial overlap among predicted disconnectomes across probability thresholds.**

| Probability threshold | C1 | C2 | C3 | C4 | ≥2/4 | ≥3/4 | 4/4 |
|---|---|---|---|---|---|---|---|
| ≥ .25 | 16,451 | 35,102 | 5,789 | 13,966 | 20,237 | 8,045 | 2,114 |
| ≥ .50 | 8,946 | 19,543 | 2,776 | 7,379 | 9,648 | 3,723 | 645 |
| ≥ .75 | 5,124 | 10,385 | 1,279 | 3,669 | 4,857 | 1,409 | 133 |

Note. *Number of voxels exceeding each probability threshold within the QuickDisco maps generated from the four lesion-associated picture-naming loci. The ≥2/4 and ≥3/4 columns indicate voxels exceeding the specified threshold in at least two or three of the four disconnectomes, respectively; 4/4 indicates voxels exceeding the threshold in all four disconnectomes. C1, anterior temporal; C2, posterior temporal–inferior parietal; C3, postcentral–perisylvian; C4, middle frontal.*

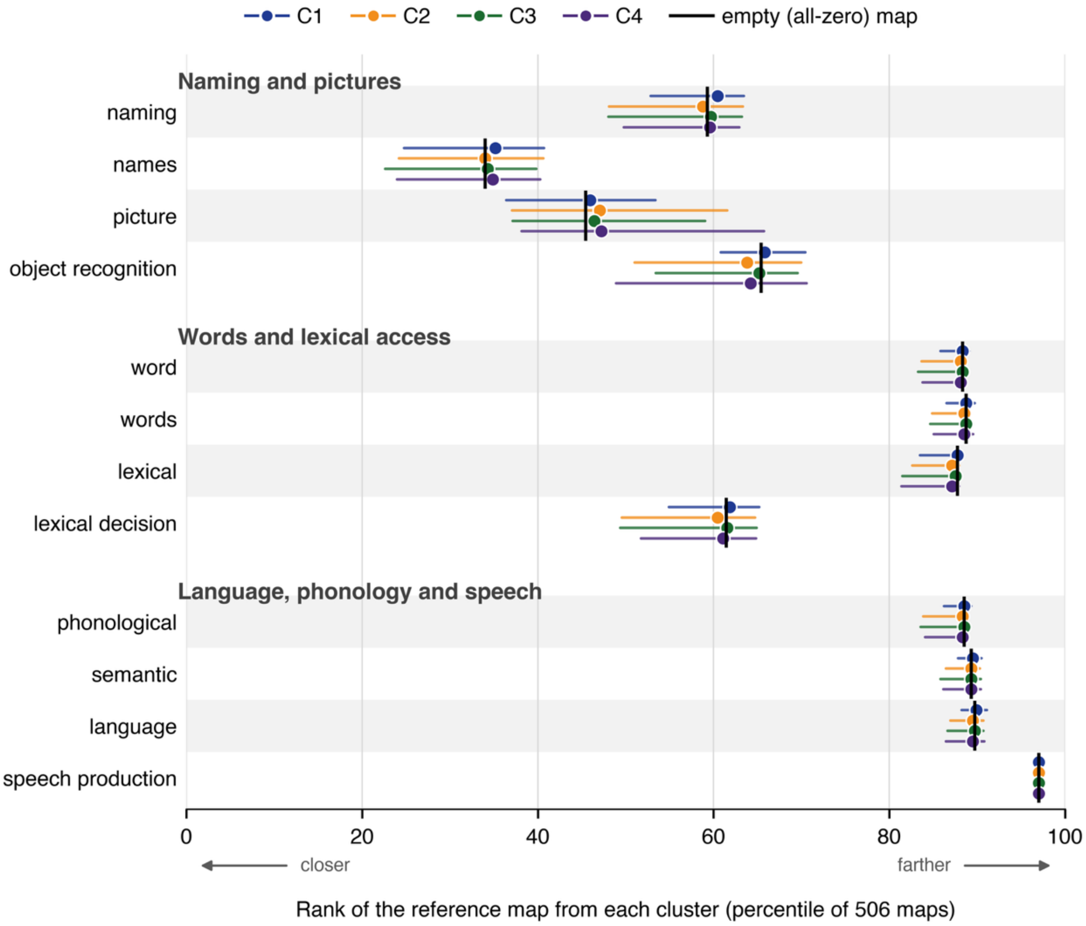


**Supplementary Figure S1 | Rank of naming- and language-related reference maps relative to each lesion-derived projection.** For each of the four lesion-associated ALE clusters (C1, anterior temporal; C2, posterior temporal–inferior parietal; C3, postcentral–perisylvian; C4, middle frontal), the Euclidean distances from the projected position to all 506 brain–cognition space (BCS) reference maps were ranked, and the rank of selected Neurosynth reference maps is expressed as a percentile (lower = closer). Points show medians and lines the 2.5th–97.5th percentile range across 100 projections; black bars mark the rank of each reference map from the position of an empty (all-zero) map. Reference maps are grouped by domain. All four clusters ranked each reference map similarly, and no differently from an empty map: the names map was comparatively close (about the 35th percentile) and the naming map intermediate (about the 60th percentile), whereas lexical, phonological, semantic, language, and speech-production maps were distant (88th–97th percentiles).

**Table S5**

| Merged term | Variants |
| --- | --- |
| action | action; actions |
| association | association; associations |
| attend | attend; attended; attending |
| belief | belief; beliefs |
| category | categories; category |
| choice | choice; choices |
| concept | concept; concepts |
| conditioned | conditioned; conditioning |
| conflict | conflict; conflicting |
| context | context; contexts |
| cue | cue; cued; cues |
| decision | decision; decisions |
| delay | delay; delayed |
| demand | demand; demanding; demands |
| detect | detect; detected; detecting |
| distractor | distractor; distractors |
| emotion | emotion; emotions |
| encode | encode; encoded; encoding |
| error | error; errors |
| executive function | executive function; executive functions |

| | |
|---|---|
| expectation | expectation; expectations |
| expression | expression; expressions |
| eye | eye; eyes |
| eye field | eye field; eye fields |
| eye movement | eye movement; eye movements |
| face | face; faces |
| facial expression | facial expression; facial expressions |
| form | form; forms |
| gain | gain; gains |
| goal | goal; goals |
| hand | hand; hands |
| imagine | imagine; imagined |
| inference | inference; inferences |
| integrate | integrate; integrated; integrating |
| intention | intention; intentions |
| judgment | judgment; judgments |
| language | language; languages |
| learn | learn; learned; learning |
| letter | letter; letters |
| listening | listened; listening |
| match | match; matching |
| memory | memories; memory |
| memory task | memory task; memory tasks |
| motor response | motor response; motor responses |
| movement | movement; movements |

| | |
| --- | --- |
| object | object; objects |
| oriented | oriented; orienting |
| picture | picture; pictures |
| prediction | prediction; predictions |
| preference | preference; preferences |
| prime | prime; priming |
| read | read; reading |
| recognize | recognize; recognized; recognizing |
| remember | remember; remembered; remembering |
| reward | reward; rewarding; rewards |
| rule | rule; rules |
| saccade | saccade; saccades |
| semantic | semantic; semantics |
| sensation | sensation; sensations |
| sentence | sentence; sentences |
| sequence | sequence; sequences |
| shifts | shifting; shifts |
| social interaction | social interaction; social interactions |
| sound | sound; sounds |
| strategy | strategies; strategy |
| switch | switch; switching |
| theory of mind | theory mind; tom |
| thought | thought; thoughts |
| value | value; values |

| | |
|---|---|
| verb | verb; verbs |
| video | video; videos |
| word | word; words |
| working memory | memory wm; wm; working memory |

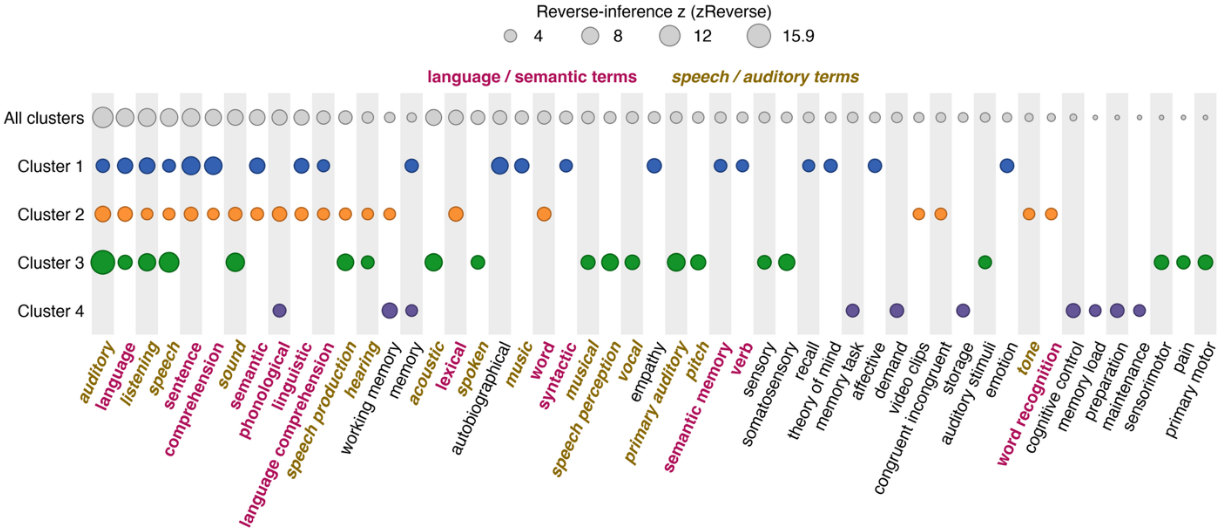


**Supplementary Figure S2 | Functional decoding with morphological variants merged.** Same analysis as Fig. 5, after merging all morphological variants of the same word (singular/plural and -ed/-ing forms) and the abbreviations of theory of mind (*tom*, *theory mind*) and working memory (*wm*, *memory wm*) into one term, whose zReverse is the highest of its variants (groups listed in Table S5); *names/naming* and *verb/verbal* were kept separate because their meanings differ. For each cluster, the 20 highest-ranked terms surviving Benjamini–Hochberg correction ($q < 0.05$) are shown (20 for C1–C3; 10 for C4). The pattern is unchanged: 51 terms, four terms (*auditory*, *language*, *listening*, *and speech*) shared by C1–C3, none shared by all four, and C4 uncorrelated with the other loci (Spearman $\rho = -0.04$ to 0.07, against 0.27 to 0.33 among C1–C3). Colours and term categories as in Fig. 5.
